# Direct binding of SLX4-XPF and SNM1A to FANCI promotes DNA interstrand crosslink repair

**DOI:** 10.64898/2026.12.09.772667

**Authors:** Benjamin A. Harrison, Catherine L.W. Miller, Themistoklis Liolios, Kate Lu, Ernst Schmid, Johannes Walter, Puck Knipscheer, Agata Smogorzewska

## Abstract

DNA interstrand crosslinks (ICLs) are covalent linkages between the two DNA strands that block replication. In S phase, ICLs are repaired by the Fanconi anemia (FA) pathway, in which nucleolytic processing of the DNA backbone unhooks the lesion, followed by translesion synthesis and homologous recombination. Here, we show that the FANCI-FANCD2 DNA clamp recruits the nucleases SLX4-XPF and SNM1A to promote ICL repair. We identify conserved, short linear motifs (SLiMs) in SLX4 and SNM1A that interact directly with FANCI. Mutating either SLiM alone partially impairs ICL repair in mammalian cells, whereas combining these mutations with disruptions of the ubiquitin-binding domains of SLX4 and SNM1A further impairs repair. Mutation of the SLiM in SLX4 also block repair of a site-specific ICL in Xenopus egg extracts. Our work reveals a multimodal mechanism that recruits nucleases to ICLs, a step essential for faithful repair of these lesions and for maintaining genome integrity.

## Introduction

DNA interstrand crosslinks (ICLs) are covalent bonds between the complementary strands of DNA that arise from endogenous metabolites such as aldehydes or from chemotherapeutics such as cisplatin or mitomycin C. ICLs prevent strand separation and, if left unrepaired, pose absolute blocks to replication and transcription (reviewed in^1^). In replicating cells, ICLs are repaired in S phase by the Fanconi anemia (FA) DNA repair pathway, a multistep process involving 23 FANC proteins and associated factors.^1–3^ Deficiency of any of the FANC proteins leads to FA, a rare genetic disease characterized by developmental abnormalities, bone marrow failure, and an increased incidence of acute myeloid leukemia (AML) and solid tumors.^4–7^ Failure to repair ICLs precisely through the FA pathway generates aberrant DNA breaks, which give rise to copy number abnormalities of oncogenes and tumor suppressor genes. ^5^ Further, somatic variants in FANC genes have been observed in over 65% of cancers in the general population, underscoring the importance of the FA pathway in maintaining genome stability and cancer suppression.^8,9^

Although ICLs are the best-understood lesions repaired by the FA pathway, the pathway’s activity is much broader. It is also required for repair at the Tus-Ter DNA-protein replication fork barrier, indicating a more general role in the repair of permanent obstacles to replication fork progression.^10^ Paradoxically, the pathway is also activated at under-replicated regions within micronuclei. There, it contributes to the chromosome shattering that drives chromothripsis and to the generation of extrachromosomal DNAs that confer resistance to anticancer therapy.^11^

The central step in ICL repair by the FA pathway is monoubiquitination of the FANCD2-FANCI heterodimer (hereafter ID2) by FANCL, the E3 ubiquitin ligase subunit of the multiprotein FA core complex.^12–16^ Each subunit of the heterodimer is monoubiquitinated on a single conserved lysine, K561 on FANCD2 and K523 on FANCI.^17–20^ ID2 forms a clamp that encircles DNA, and monoubiquitination of FANCD2 locks the clamp.^19,20^ FANCI ubiquitination follows that of FANCD2. Its function is less clear, but it has been proposed to stabilize FANCD2 ubiquitination, making ring opening more difficult.^16,21^. The next step in repair involves recruitment of nucleases to the ICL, allowing incision of one DNA strand on either side of the ICL (“unhooking”). Nuclease recruitment requires FANCD2 ubiquitination ^22^, but the mechanism is otherwise unclear. Unhooking generates a substrate for translesion DNA synthesis across the unhooked adduct, which requires REV1 and Pol ζ. Homology-directed repair using the sister chromatid as a template then restores two intact, fully replicated daughter duplexes.^23,24^ ID2 is deubiquitinated by USP1-UAF1, which also deubiquitinates PCNA.^25–28^

Multiple nucleases have been implicated in FA pathway-dependent and -independent ICL repair. XPF/FANCQ-ERCC1 (hereafter referred to as XPF) is a 3’ flap endonuclease that is essential for ICL repair *in vitro,* in cell culture, and in FA patients.^22,29–31^ The function of XPF in the FA pathway depends on its interaction with SLX4/FANCP, which it binds through the MUS312/MEI9 interaction-like (MLR) domain in SLX4.^22,31,32^ In contrast, XPF’s function in nucleotide excision repair requires interaction with XPA.^33^ SLX4 also scaffolds the MUS81-EME1 and SLX1 nucleases through separate domains. These nucleases are not required for ICL unhooking but instead process homologous recombination intermediates.^22,31,32^ Two additional nucleases, SNM1A/DCLRE1A and FAN1, have been implicated in ICL repair, although mutations in the genes coding for these proteins have not been identified in FA patients. Instead, biallelic pathogenic variants in FAN1 cause karyomegalic interstitial nephritis (KIN), a chronic kidney disease^34^. Both SNM1A and FAN1 localize to psoralen-induced ICLs in cells, and both possess 5′-to-3′ exonuclease activity that can digest DNA past an ICL *in vitro*.^35–37^ Loss of SNM1A in mice or of FAN1 in human or mouse cells causes only modest sensitivity to ICL-inducing agents, whereas combined loss causes exquisite sensitivity.^34,35,38,39^ This genetic redundancy may mask the individual importance of each nuclease and could explain why mutations in these genes have not been found in FA patients. Taken together, current data are consistent with a model in which XPF, SNM1A, and FAN1 cooperate to unhook ICLs. SLX4-scaffolded XPF makes the initial incision, generating an entry site for the 5′-to-3′ exonucleases SNM1A or FAN1, which digest past the crosslink to complete unhooking. These nucleolytic steps are essential for ICL repair, yet how each nuclease is recruited to the crosslink remains unknown.

Here, we addressed how nucleases are recruited during ICL repair. We identify and validate a multimodal mechanism of nuclease recruitment, comprising (i) direct protein–protein interactions between FANCI and SLX4 and between FANCI and SNM1A, and (ii) separate requirements for the FANCI monoubiquitination site and the ubiquitin binding zinc-finger domains of SLX4 or SNM1A. Additionally, SNM1A requires a PCNA interacting motif for full function in ICL repair. These findings expand the role of the critical ID2 heterodimer during ICL repair to include serving as a recruitment platform for ICL nucleases.

## Results

### SLX4 and SNM1A use short linear motifs to interact with FANCI

To understand how SNM1A and the XPF-SLX4 complex are recruited to ICL-stalled replisomes, we consulted predictome.org, in which ∼300 core genome maintenance proteins were modeled in an all-by-all matrix of binary structure predictions using AlphaFold-Multimer. By several metrics, both SNM1A and SLX4 were confidently predicted to interact with FANCI (**Figures 1A, 1B, S1A-H**).^40^ We focused on an interaction interface between FANCI-SLX4 and FANCI-SNM1A that was observed across all five predicted models (**Figures 1B, S1A-D)**. Three helices in FANCI form an interface that interacts with both SLX4 and SNM1A. This interface, which we termed the <u>n</u>uclease <u>b</u>inding <u>d</u>omain (NBD), sits on the face of FANCI opposite the one where FANCI dimerizes with FANCD2. We superimposed the predicted FANCI–SLX4 and FANCI–SNM1A complexes onto a previously published structure of the human ubiquitinated FANCD2–FANCI heterodimer bound to DNA (PDB 6VAE)^20^ and observed no steric clashes with FANCD2, DNA, or ubiquitin **(Figure S1E)**, indicating that these newly identified interactions are compatible with FANCI’s known interactions during ICL repair.

**Figure 1.**
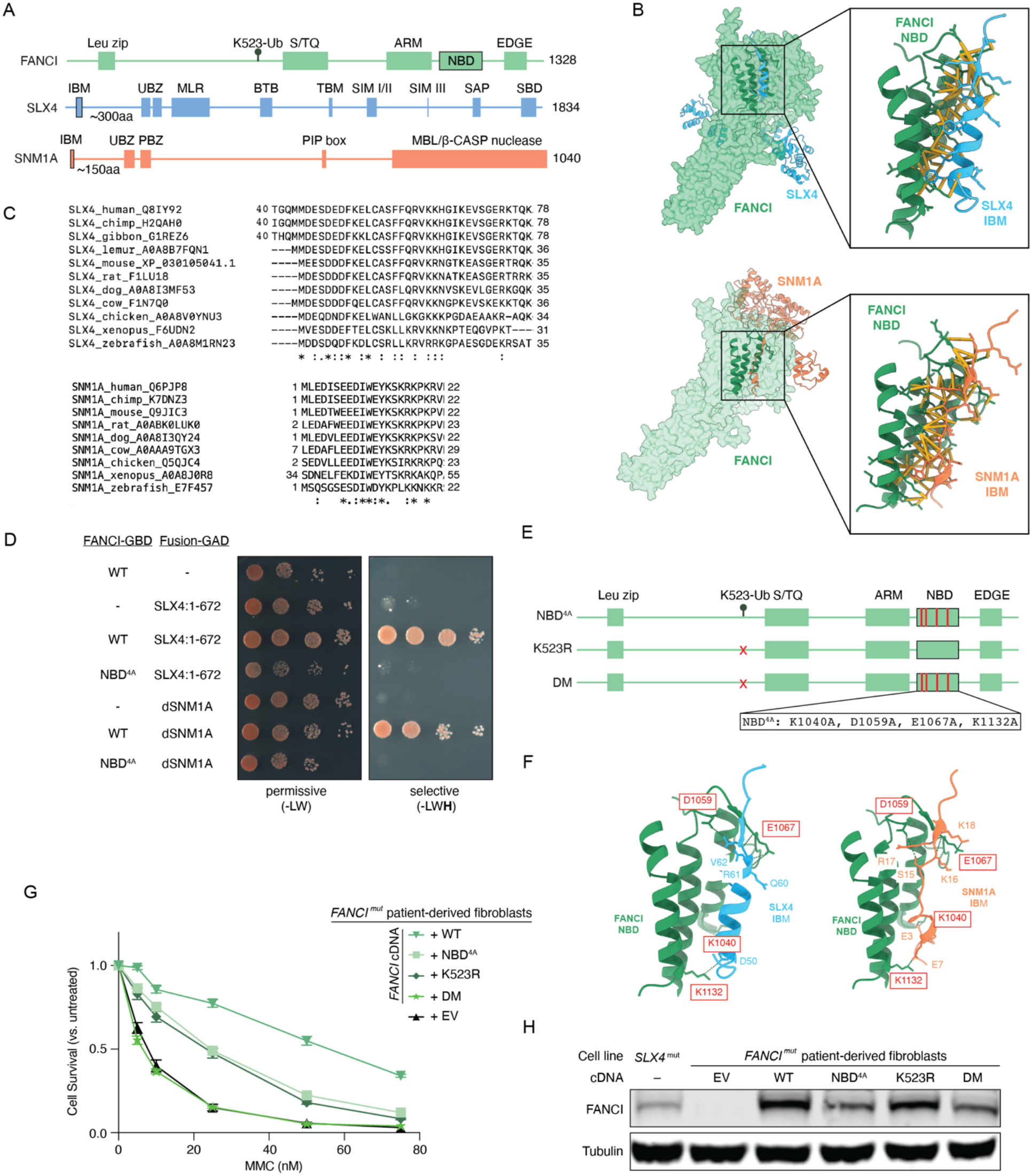
FANCI binds SLX4 and SNM1A through a conserved nuclease-binding domain. **(A)** Schematics of FANCI, SLX4, and SNM1A the nuclease binding domain (NBD) on FANCI and the FANCI binding motif (IBM) on SLX4 and SNM1A. Other notable domains on SLX4 include Ubiquitin binding zinc finger domain (UBZ), XPF binding MUS312/MEI9 interaction-like region (MLR), Mus81-EME1-binding SAF-A/B, Acinus, PIAS (SAP), Slx1-binding domain (SBD). SNMA1 domains include UBZ domain, poly(ADP-ribose)-binding zinc finger (PBZ), and PCNA-interacting peptide (PIP). **(B)** Top AlphaFold models of the FANCI-SLX4 (top) and FANCI-SNM1A (right) complexes. FANCI, green; SLX4, blue; SNM1A, orange. Disordered/low confidence regions have been removed for visualization. Insert indicates contacts between the NBD and IBM with a threshold of PAE ≤8Å and dist≤6Å. **(C)** Clustal Omega multi-sequence alignment for SLX4 (top) or SNM1A (bottom) in vertebrates. Asterisk (*) indicates fully conserved residues, colon (:) indicates strongly conserved residues that share biochemical or charge properties, period (.) indicates weakly conserved residues that have similar biochemical properties. We note there is an unexplored N-terminal expansion of SLX4 in the anthropoid lineages. **(D)** Yeast two-hybrid assay. Yeast were co-transformed with GAL4 DNA-Binding Domain (GBD)-fused FANCI^WT^ or FANCI^NBD-4A^ and GAL4 Activation Domain (GAD)-fused SLX4(1-672) or nuclease-dead SNM1A (dSNM1A). All constructs were tested for autoactivation by co-transformation with the complementary empty vector. Yeast were spotted in tenfold serial dilutions on permissive (SD -LW) and selective (SD -LWH) medium. n = 3 independent experiments. **(E)** Schematic of FANCI with indicated mutations in either the NBD domain or a lysine to arginine substitution at position 523 (K523R). DM, double mutant carrying both K523R and NBD^4A^ mutations. **(F)** AlphaFold modeling of the mutated residues in the FANCI^NBD-4A^ mutant, contacted residues with SLX4 (left) or SNM1A (right) are indicated). **(G)** Survival of complemented FANCI^mut^ patient-derived fibroblasts across increasing doses of MMC. n = 3 biological replicates, error bars are standard error mean and significance was calculated by one-way ANOVA. **(H)** Immunoblot of *FANCI^mut^* patient-derived fibroblasts complemented with the indicated cDNAs untreated or treated with 1 µM MMC for 14 hours. Non-ubiquitinated (I) and ubiquitinated (I-Ub) HA-tagged FANCI are indicated.

Both SLX4 and SNM1A are predicted to use a short linear motif (SLiM) in their N-termini to interact with the FANCI NBD **(S1A-D)**; which we termed the FANC<u>I</u>-<u>b</u>inding <u>m</u>otif (IBM). The SLX4 IBM and SNM1A IBM are highly conserved across vertebrates (**Figure 1C**). Furthermore, they share a similar charge distribution that is predicted to form electrostatic interactions with the FANCI NBD **(Figures S1F-G)**. In addition, a series of conserved hydrophobic residues also form predicted contacts within a hydrophobic pocket in the FANCI NBD **(Figure S1H)**.

To assess whether the newly identified FANCI NBD is required for its interaction with SLX4 or SNM1A, we performed a yeast two-hybrid assay (see **Figure S1I** for a schematic). *Saccharomyces cerevisiae* lacks the canonical mammalian FA pathway and therefore provides a suitable system in which to test direct interactions between FA pathway components. We tested for interactions between FANCI and either an N-terminal fragment of SLX4 that is competent for ICL repair^32^ or nuclease-dead SNM1A^41^ (**Figure 1D**). FANCI interacted with both SLX4^WT^ and SNM1A^WT^. To test if this interaction is dependent on the FANCI NBD, we generated a FANCI mutant in which four residues predicted to interact with SLX4 and SNM1A were mutated to alanine (FANCI^NBD-4A^) (**Figures 1E, 1F**). Both the FANCI–SLX4 and FANCI– SNM1A interactions were lost in the FANCI^NBD-4A^ mutant (**Figure 1D**). Western blotting of lysates from the transformed yeast showed that all proteins were expressed, indicating that the loss of growth on selective media reflects loss of the protein–protein interaction rather than poor expression of the mutant protein (**Figure S1J**).

To test whether these proteins also interact in mammalian cells, we transiently transfected HEK293T cells with HA/Flag-tagged GFP, as a negative control, or FANCI^WT^ and performed immunoprecipitation with a FLAG antibody. Exogenously expressed FANCI co-immunoprecipitated both endogenous XPF and SNM1A, indicating that FANCI can be found in complexes with XPF and SNM1A in mammalian cells (**Figure S1K**).

### The FANCI NBD and monoubiquitination are both required for ICL repair

To evaluate the functional consequences of disrupting the FANCI-SLX4 and FANCI-SNM1A interactions, we stably expressed FANCI^WT^ or FANCI^NBD-4A^ in FANCI-deficient patient-derived fibroblasts^31^ and assessed sensitivity to the crosslinking agent mitomycin C (MMC). As expected, the FANCI-deficient fibroblasts were sensitive to MMC, and this sensitivity was fully rescued by FANCI^WT^. In contrast, cells expressing FANCI^NBD-4A^ were partially sensitive, indicating that interactions mediated by the FANCI NBD contribute to ICL repair in mammalian cells (**Figure 1G-H**).

Given that cells expressing FANCI^NBD-4A^ were not as sensitive as those expressing empty vector-expressing cells, we hypothesized that another region of FANCI is also required for ICL repair. Lysine 523 of FANCI is monoubiquitinated by the E3 ligase of the FA core complex.^16,18,42^ Mutating K523 to arginine (FANCI^K523R^) has previously been shown to confer partial MMC sensitivity,^18^ a phenotype distinct from that of the analogous FANCD2 K561R mutation, which causes extreme sensitivity.^17^ We therefore tested whether combining K523R with NBD-4A, hereafter the double mutant (FANCI^DM^; **Figure 1E**), would abolish FANCI function in ICL repair. Cells expressing FANCI^K523R^ showed MMC sensitivity comparable to that of cells expressing FANCI^NBD-4A^ (**Figure 1G**). In contrast, cells expressing FANCI^DM^ were as sensitive as empty vector-expressing cells (**Figure 1G**). Western blotting demonstrated that all constructs were expressed at levels greater than endogenous FANCI in human-derived fibroblasts (**Figure 1H**), indicating that limited FANCI expression was not responsible for the phenotypes observed. Further, we confirmed that FANCI^WT^ and FANCI^NBD-4A^, but not FANCI^K523R^ or FANCI^DM^, were ubiquitinated after MMC treatment (**Figure S2A**). We conclude that both the NBD and monoubiquitination site, K523, are required for full FANCI function in ICL repair.

Cells complemented with FANCI^K523R^ or FANCI^DM^ showed reduced, but detectable FANCD2 ubiquitination compared with cells expressing FANCI^WT^ or FANCI^NBD-4A^ (**Figure S2A**). This is consistent with previous work showing that FANCD2 ubiquitination precedes FANCI ubiquitination, and that FANCI ubiquitination in turn stabilizes FANCD2 ubiquitination.^16,18,42,43^ The FANCI^K523R^ and FANCI^DM^ mutants may therefore destabilize FANCD2 ubiquitination and reduce ID2 binding to chromatin in cells. This, rather than impaired nuclease recruitment, could contribute to the cellular sensitivity of these mutants.

To test this model, we performed a proximity ligation assay (PLA), which detects proteins within approximately 40 nm of one another,^44^ between exogenously expressed FANCI^WT^ or FANCI^NBD-4A^ and endogenous FANCD2 in the presence of ICL inducing damage. Because unbound complexes are removed during the wash steps, no PLA signal is detected unless ID2 is chromatin-bound. FANCI^NBD-4A^ caused a small reduction in FANCI–FANCD2 PLA foci, whereas FANCI^K523R^ and FANCI^DM^ showed a substantially stronger defect (**Figures S2B-D**). Next, we performed immunofluorescence with and without Triton X-100 pre-extraction, which removes all proteins not bound to chromatin. Without pre-extraction, FANCD2 and FANCI nuclear staining intensities were similar across all complemented mutant cell lines, with FANCI^WT^ showing a higher intensity (**Figure S2E**). After pre-extraction, nuclear FANCI foci were dramatically reduced in the FANCI^K523R^ and FANCI^DM^ mutants, mirroring the FANCI–FANCD2 PLA results (**Figure S2F**, left). Lastly, we examined FANCD2 foci. Lastly, we examined FANCD2 foci, which indicate FA pathway activation. These followed a pattern similar to that of FANCI staining across the mutants (**Figure S2F**, right).

Although total FANCD2-Ub and chromatin-bound ID2 were both reduced in the FANCI^K523R^ and FANCI^DM^ mutants, these defects did not track with the cellular sensitivity phenotypes observed in experiments shown above, where FANCI^K523R^ retained partial function, rescuing MMC sensitivity to a measurable degree, whereas FANCI^DM^ phenocopied complete loss of FANCI (**Figure 1G**). We infer that a small pool of functional ID2 persists on chromatin in FANCI^K523R^-expressing cells and that its chromatin binding may be unstable and difficult to visualize in our assays. We therefore favor a model by which a downstream function, such as nuclease recruitment discussed below, contributes to the observed ICL repair defects rather than solely failure to stably recruit ID2 to chromatin.

### The FANCI-NBD and monoubiquitination are required for SLX4/XPF localization

To determine whether the FANCI^NBD-4A^ and FANCI^K523R^ mutations impair nuclease recruitment, we first focused on the interaction between FANCI and SLX4/XPF, as XPF has a well-characterized role as a nuclease during FA-mediated ICL repair.^1,32,45^ We performed PLA to visualize recruitment of XPF to presumptive ICL sites in cells expressing FANCI^NBD-4A^, FANCI^K523R^, or FANCI^DM^. Because SLX4 scaffolds XPF, we interpret changes in XPF localization after ICL induction as reflecting changes in SLX4 recruitment. The activity measured here is distinct from the role of XPF in NER, which requires neither SLX4 scaffolding nor FANCI/FANCD2.^46^

When we assessed the proximity of exogenously expressed FANCI to endogenous XPF in complemented FANCI-deficient patient-derived fibroblasts, we observed significantly fewer PLA foci with FANCI^NBD-4A^ or FANCI^K523R^ than with FANCI^WT^, and a further reduction with FANCI^DM^ (**Figures 2A, 2B, S3A,** and **S3B**). These results indicate that both the NBD and K523 monoubiquitination of FANCI are required for efficient XPF recruitment, and that disrupting both further reduces XPF localization to FANCI at presumptive ICL sites in cells.

**Figure 2.**
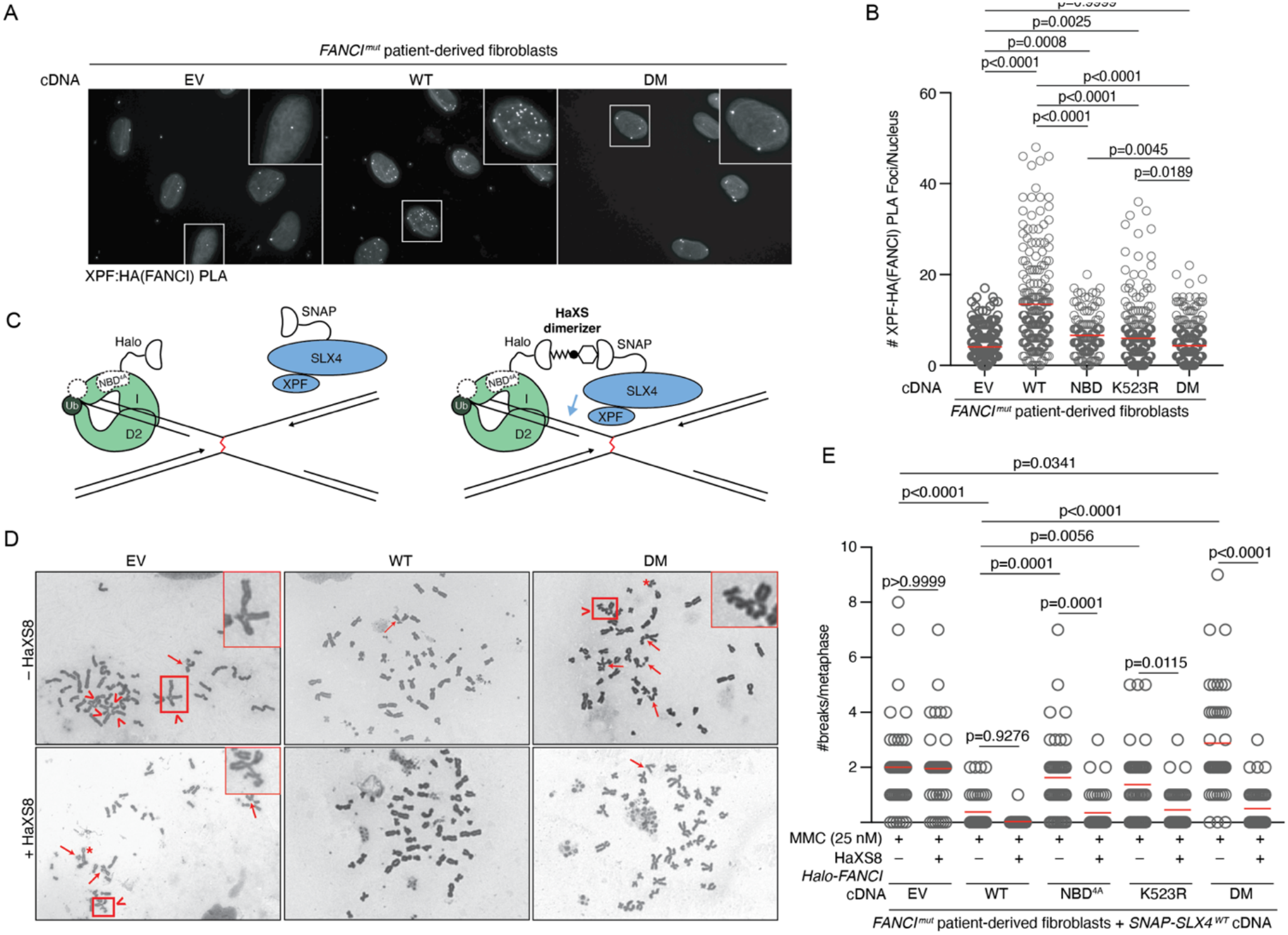
The FANCI NBD and ubiquitination at lysine 523 are required for DNA crosslink repair and for SLX4 recruitment. (A) Representative images of a proximity ligation assay (PLA) between XPF and HA-tagged FANCI in complemented *FANCI^mut^* patient-derived fibroblasts treated with 1µM MMC. A representative nucleus is shown as an inset. **(B)** Quantification of the PLA shown in (A) and Figure S3A. Red bars indicate the mean. Statistical analysis was calculated by one-way ANOVA. At least 200 nuclei were scored per genotype; n = 2 biological replicates. **(C)** Schematic of the chemically induced dimerization assay, in which HaXS8 dimerizes SNAP-tagged SLX4 with Halo-tagged FANCI. **(D)** Representative metaphases quantified in (E). Asterisks, gaps; arrowheads, breaks; arrows, radial chromosomes. Insets show radial chromosomes where present. **(E)** Quantification of breaks, gaps, and radials in metaphase spreads from 25nM MMC-treated *FANCI^mut^* patient-derived fibroblasts complemented with SNAP-SLX4-WT and the indicated Halo-FANCI constructs, with or without HaXS8, as shown in (D) and Figure S3D. Red bars indicate the mean. Statistical analysis was by one-way ANOVA. At least 40 metaphase spreads were scored per genotype; n = 2 biological replicates.

To assess the FANCI mutants in a parallel assay, we scored chromosome aberrations in metaphase spreads after treatment with a DNA crosslinking agent. Loss of the FA pathway produces characteristic radial chromosomes on metaphase spreads, which are used for clinical diagnosis of FA.^5,7^ We reasoned that disrupting the interaction between FANCI and the nucleases would increase chromosome breakage after MMC treatment, and, conversely, that forcing the two proteins together would rescue this phenotype even in the context of the FANCI mutants. We therefore used the SNAP/Halo chemical dimerizer HaXS8 to induce dimerization of SNAP-tagged wild-type SLX4 with Halo-tagged wild-type or mutant FANCI in FANCI-deficient patient-derived fibroblasts (**Figure 2C**). These cells still express endogenous SLX4, which is unaffected by the treatment because it lacks the SNAP tag. As expected, cells complemented with any of the FANCI mutants showed increased chromosome breaks, gaps, and radials, with FANCI^DM^-complemented cells showing the greatest number (**Figures 2C–2E, S3C, –HaXS8**). Co-treatment with HaXS8 decreased chromosome breakage to wild-type levels in all cells expressing FANCI mutants (**Figures 2C–2E, S3C, +HaXS8**). The dimerizer had no effect on breakage in cells expressing the Halo-tagged empty vector, indicating that HaXS8 itself does not alter chromosome integrity. Together, these results indicate that recruitment of SLX4 to sites of damage through its interaction with FANCI is required for ICL repair.

### The SLX4 FANCI-binding motif (IBM) and ubiquitin-binding zinc finger domains (UBZs) cooperate to promote ICL repair

To test whether the reciprocal binding surface on SLX4, its predicted FANCI-binding motif (IBM), is required for the interaction with FANCI, we mutated to alanine three residues within the IBM that are predicted to contact FANCI (**Figures 3A, S4A; SLX4^IBM-3A^**). These residues correspond to charged residues conserved between the SLX4 and SNM1A IBMs (**Figures 1C, S1F**). We then repeated the yeast two-hybrid assay, pairing the N-terminal SLX4^WT^ or SLX4^IBM-3A^ constructs with wild-type FANCI or with XPF (**Figures 3B, S4B**). SLX4^IBM-3A^ retained binding to XPF but failed to interact with FANCI, indicating that the substitutions selectively disrupted the FANCI–SLX4 interaction without compromising the overall folding of the expressed protein.

**Figure 3.**
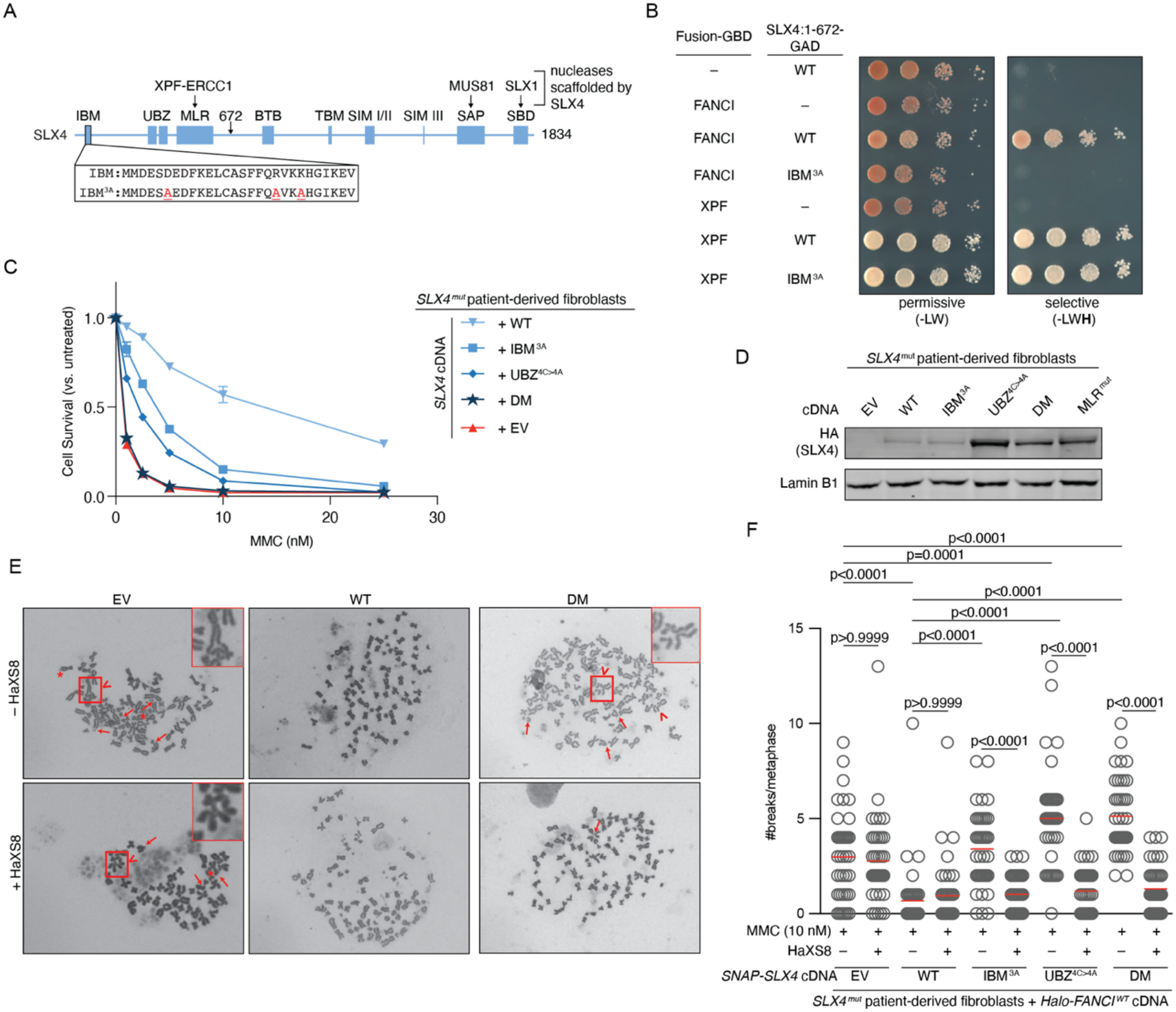
The SLX4 IBM and UBZ regions are required for ICL repair. **(A)** Schematic of SLX4 showing the regions that scaffold nucleases acting in several DNA damage response pathways. The IBM is highlighted and the substitutions are indicated (IBM^3A^). Residue 672 marks the C-terminal boundary of the construct used in the yeast two-hybrid assays (Figures 1D and 3B). **(B)** Yeast two-hybrid assay. Yeast were co-transformed with GBD-FANCI^WT^ or GBD-XPF^WT^ and GAD-SLX4(1-672)^WT^ or GAD-SLX4(1-672)^IBM-3A^. All constructs were tested for autoactivation by co-transformation with the complementary empty vector. Yeast were spotted in tenfold serial dilutions on permissive (SD -LW) and selective (SD -LWH) medium. n = 3 independent experiments. **(C)** Survival of complemented SLX4^mut^ patient-derived fibroblasts across increasing doses of MMC. SLX4^DM^, double mutant carrying both IBM^3A^ and UBZ^4C>4A.^ n = 3 biological replicates. Error bars are standard error mean. **(D)** Immunoblot of complemented SLX4mut patient-derived fibroblasts. (**E)** Representative metaphases quantified in (F). Asterisks, gaps; arrowheads, breaks; arrows, radial chromosomes. Insets show radial chromosomes where present. (**F)** Quantification of breaks, gaps, and radials in metaphase spreads from 10nM MMC-treated SLX4^mut^ patient-derived fibroblasts complemented with Halo-FANCI^WT^ and the indicated SNAP-SLX4 constructs, with or without HaXS8, as shown in (E) and Figure S4F. Red bars indicate the mean. Statistical analysis was by one-way ANOVA. At least 40 metaphase spreads were scored per genotype; n = 1 experiment.

We hypothesized that the SLX4^IBM-3A^ mutant would phenocopy the effects of mutating the FANCI NBD. We therefore complemented previously described SLX4-deficient patient-derived fibroblasts^31,47^ with full-length SLX4^WT^ or SLX4^IBM-3A^. SLX4^WT^ rescued MMC sensitivity, whereas cells complemented with SLX4^IBM-3A^ were partially sensitive (**Figure 3C**). As with FANCI, the partial rescue by SLX4^IBM-3A^ suggested that another region of SLX4 also contributes to ICL repair. SLX4 contains two adjacent ubiquitin-binding zinc finger (UBZ) domains that are required for ICL repair by the FA pathway^31,48^ (**Figure 3A**). We therefore asked whether the UBZ domains account for the residual repair activity of SLX4^IBM-3A^. We complemented the SLX4-deficient cells with an SLX4^UBZ-4C>4A^ mutant, in which the two zinc-coordinating cysteines in each UBZ domain were mutated to alanine so that the domains can no longer bind ubiquitin, and with a double mutant (SLX4^DM^) carrying both the SLX4^UBZ-4C>4A^ and SLX4^IBM-3A^ substitutions. SLX4^UBZ-4C>4A^ rescued MMC sensitivity partially, comparable to SLX4^IBM-3A^, whereas SLX4^DM^ did not rescue at all (**Figure 3C**). All proteins were expressed at levels equal to or greater than that of wild-type SLX4, indicating that the differences in sensitivity did not reflect insufficient mutant protein expression (**Figure 3D**).

In addition to scaffolding XPF during ICL repair, SLX4 also scaffolds the nucleases MUS81-EME1 and SLX1 during double-strand break repair.^31^ To test whether mutations in SLX4 affect these other DNA repair activities, we assessed the sensitivity of complemented cells to camptothecin (CPT) and olaparib (PARPi), known DNA-damaging agents whose lesions require MUS81–EME1 and SLX1, but not XPF (**Figure 3A**).^31^ Cells complemented with any of the SLX4 mutants showed no sensitivity to CPT (**Figure S4C**) or PARPi (**Figure S4D**), suggesting that mutating these regions selectively affects SLX4 ICL repair activity. Further indicating that these mutations are specific to SLX4’s role in ICL repair, cells complemented with SLX4^DM^ were as sensitive to MMC as cells complemented with SLX4^MLRmut^, a mutant form of SLX4 that cannot bind XPF and, therefore, is completely deficient in ICL repair activity (**Figure S4E**).^32,49^

To test whether the functional defects resulted from loss of the FANCI–SLX4 interaction, we performed the reciprocal chemically induced dimerization experiment shown in **Figures 2C–E**, using SLX4-mutant patient-derived fibroblasts complemented with Halo-FANCI^WT^ together with SNAP-SLX4^WT^ or mutant cDNAs. As expected, cells transduced with the mutant SLX4 constructs showed substantially more chromosome breaks, with SNAP-SLX4^DM^ showing the highest number (**Figures 3E, 3F, and S4F, – HaXS8**). Treatment with HaXS8 reduced breakage to wild-type levels (**Figures 3E, 3F, and S4F, +HaXS8**). As in the FANCI-mutant cells, SLX4-XPF function therefore depends on the interaction of SLX4 with FANCI.

SLX4 has been reported to interact with monoubiquitinated PCNA in the maintenance of alternative lengthening of telomeres (ALT).^50,51^ The N-terminal UBZ domain of SLX4 binds monoubiquitinated PCNA, and three noncanonical PCNA-interacting peptide (PIP) boxes in SLX4 have also been proposed to recognize PCNA directly.^50^ Because one of these inverted PIP boxes lies within the region of SLX4 that AlphaFold predicts to contact FANCI, we asked whether SLX4^IBM-3A^ also disrupts the interaction with PCNA. In a yeast two-hybrid assay pairing PCNA with N-terminal SLX4^WT^ or SLX4^IBM-3A^, we detected no interaction with either construct (**Figure S4G**), indicating that our truncated SLX4, which contains all three proposed PIP boxes, does not directly bind PCNA in this system.

### The SLX4 IBM and UBZ requirement for ICL repair is conserved in *Xenopus* egg extracts

We have shown that the FANCI NBD and the SLX4 IBM domains suppress sensitivity to MMC-induced ICLs in mammalian cells. To test the contribution of these domains to ICL repair directly, we monitored repair of a cisplatin ICL-containing plasmid in *Xenopus* egg extract. This system recapitulates replication-coupled, FA pathway-dependent ICL repair on a site-specific ICL, allowing precise molecular dissection of the repair process.^22,24,52^

The SLX4 IBM and UBZ domains are conserved in *Xenopus*, motivating us to make the analogous alanine substitutions in the *X. laevis* SLX4 protein (**Figures 4A and S1E**). We depleted endogenous SLX4 from egg extract and added back recombinant wild-type or mutant SLX4 purified from insect cells (**Figures 4B and S5A**). A cisplatin ICL-containing plasmid (pICL) was replicated in these extracts, and ICL repair was measured by the regeneration of a SapI restriction site that becomes accessible only after repair (**Figures 4C and S5B-D**). While the SLX4 depleted extract did not support ICL repair, addition of wild-type SLX4 restored ICL repair over time. The SLX4^IBM-3A^, SLX4^UBZ-4C>4A^, and SLX4^DM^ were all unable to rescue ICL repair. Importantly, FA pathway activation, measured by FANCD2 ubiquitination during repair, was not affected in any of these mutations (**Figure 4D**). These data support the results in human cells, indicating that the MMC sensitivity of the SLX4 mutants reflects a defect in crosslink repair.

**Figure 4.**
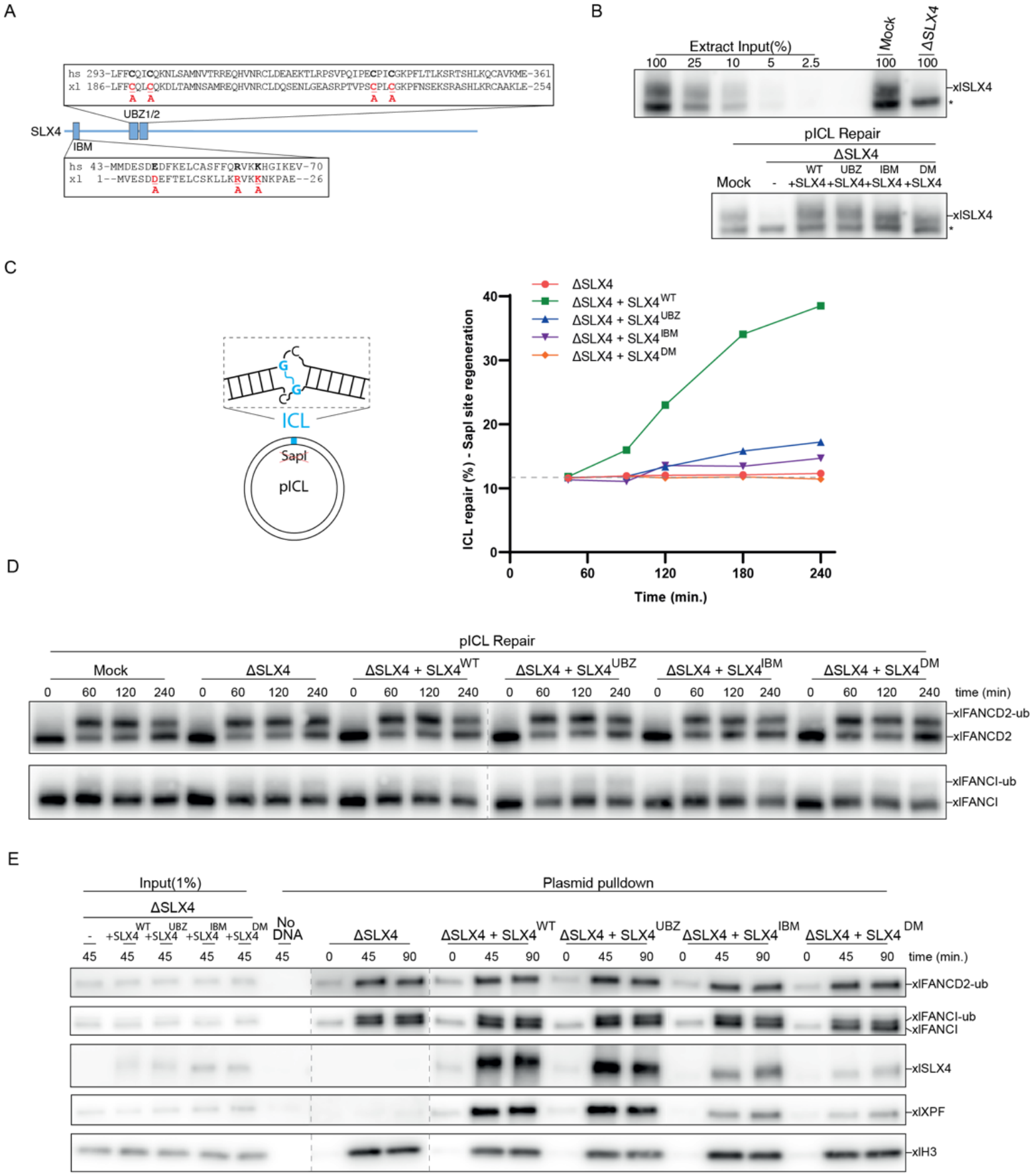
The SLX4 IBD and UBZ domains are required for ICL repair in *Xenopus* egg extract, but only the IBD domain is required for SLX4 recruitment at the ICL. **(A)** Alignment of the human and *X. laevis* SLX4 IBM and UBZ sequences, with the residues substituted in mutants indicated. **(B)** Western blot analysis of mock and SLX4-depleted (ΔSLX4) egg extract alongside a titration of undepleted extract (top panel). ΔSLX4 extract was complemented with wild-type (SLX4^WT^) or mutant recombinant xlSLX4 (SLX4^UBZ^ or SLX4^IBM^ or SLX4^DM^). SLX4 levels were analyzed by western blot (bottom panel). **(C)** UBZ and IBD mutants of SLX4 impair ICL repair. Schematic of the pICL replicated in the extracts. The absolute ICL repair efficiency is plotted. Repair was calculated based on the regeneration of the SapI recognition site. Dotted line indicates SapI fragments from contaminating uncrosslinked plasmid present in pICL preparations. This is representative of three independent experiments (duplicate in S6D). **(D)** FANCD2 and FANCI ubiquitination during ICL repair. Extracts were used to replicate an ICL-containing plasmid (pICL). During pICL replication, total extract samples were analyzed by western blot for FANCD2 and FANCI to monitor ubiquitination levels. Dotted lines indicate where blots were cropped. **(E)** Protein recruitment during ICL repair. During pICL replication, plasmids were isolated by LacR pull-down. Bound proteins (right) and a 1% input sample (left) were analyzed by western blot for the indicated proteins. Dotted lines indicate where blots were cropped. This is representative of two independent experiments.

To determine whether the repair defect reflects a failure to recruit specific proteins to the plasmid, we performed plasmid pull-downs using biotinylated LacR-coated beads followed by immunoblotting. FANCI and FANCD2 association with the plasmid was unchanged across all conditions. However, the SLX4 mutants differed in plasmid binding: extracts containing SLX4^WT^ or SLX4^UBZ-4C>4A^ showed comparable SLX4 levels recruited to pICL during repair, while SLX4^IBM-3A^ and SLX4^DM^ showed markedly reduced levels (**Figure 4E**). XPF recruitment followed the same pattern. These data suggest that the IBM functions primarily to localize SLX4/XPF to the ICL, whereas the UBZ domains may act subsequently to position the complex for incision. Both contributions are required, as SLX4^DM^ is more defective in recruitment than either single mutant. Although we lack the resolution to see a clear difference in ICL repair between the single and double mutants, the further reduction in SLX4 and XPF recruitment in the double mutant is consistent with the increased MMC sensitivity in human cells.

### The SNM1A IBM, UBZ, and PIP box all contribute to ICL repair and localization

The structural modeling and yeast two-hybrid assays revealed that the FANCI NBD binds not only SLX4 but also the nuclease SNM1A (**Figures 1B–1E**). SNM1A is an exonuclease that can digest DNA past an ICL, initiating from a 5′ incision such as the one generated by XPF.^1,45^ To test whether the predicted FANCI-binding motif (IBM) of SNM1A mediates this interaction, we generated four alanine substitutions in the SNM1A-IBM (SNM1A^IBM-4A^) (**Figures 5A, S6A**). In a yeast two-hybrid assay pairing FANCI^WT^ with nuclease-dead SNM1A, the SNM1A^IBM-4A^ substitutions abolished interaction with FANCI (**Figures 5B and S6B**). As with SLX4, the IBM of SNM1A is therefore required for its direct interaction with FANCI.

**Figure 5.**
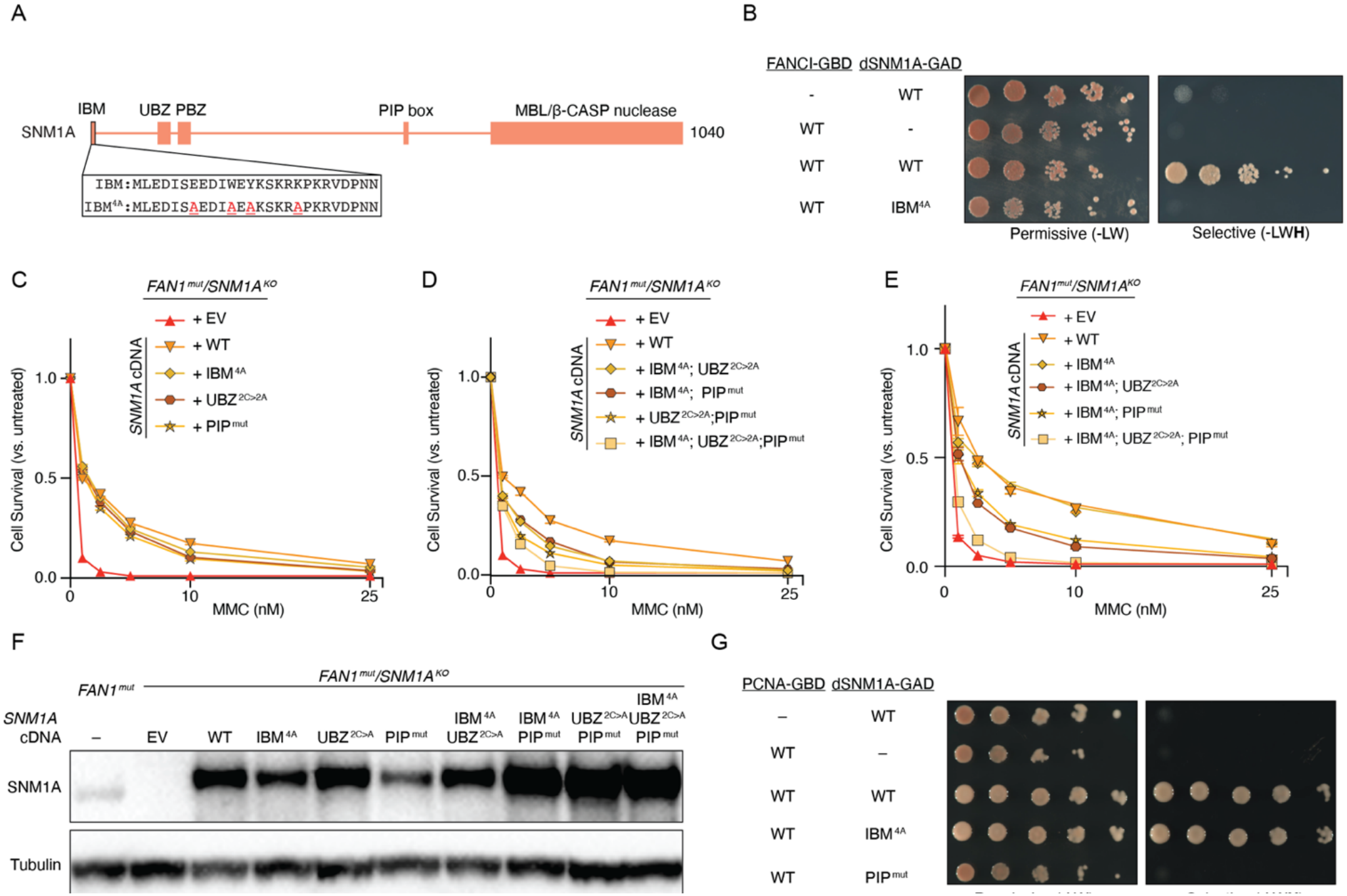
SNM1A IBM, UBZ, and PIP domains are required for ICL repair. **(A)** Schematic of SNM1A. The IBM is highlighted and the substitutions are indicated (IBM^4A^). **(B)** Yeast two-hybrid assay. Yeast were co-transformed with GBD-FANCI-WT and GAD-tagged nuclease-dead SNM1A (dSNM1A), either WT or IBM^4A^. All constructs were tested for autoactivation by co-transformation with the complementary empty vector. Yeast were spotted in tenfold serial dilutions on permissive (SD -LW) and selective (SD -LWH) medium. n = 3 independent experiments. **(C)** Survival of single mutant-complemented FANCI^mut^/SNM1A^KO^ patient-derived fibroblasts across increasing doses of MMC. n = 2 biological replicates. Error bars are standard error mean. Panels (C) and (D) represent data from the same experiment, split for visualization; the same +EV and +*SNM1A^WT^* data are shown in both panels for reference. **(D)** Survival of double or triple mutant-complemented FAN1^mut^;SNM1A^KO^ cells across increasing doses of MMC. n = 2 biological replicates. Error bars are standard error mean. **(E)** Survival of indicated complemented FAN1^mut^;SNM1A^KO^ cells across increasing doses of MMC. n = 2 biological replicates. Error bars are standard error mean. **(F)** Immunoblot of FAN1^mut^;SNM1A^KO^ fibroblasts complemented with the indicated SNM1A constructs. Non-complemented FAN1^mut^ fibroblasts are shown as a control. **(G)** Yeast two-hybrid assay. Yeast were co-transformed with GBD-PCNA-WT and GAD-tagged dSNM1A, either WT, IBM^4A^, or PIP^2A^. All constructs were tested for autoactivation by co-transformation with the complementary empty vector. Yeast were spotted in tenfold serial dilutions on permissive (SD -LW) and selective (SD -LWH) medium. n = 2 independent experiments.

No FA patients with SNM1A mutations have been reported, and loss of SNM1A alone confers only very mild sensitivity to ICL-inducing agents.^35,38,53^ However, loss of both SNM1A and FAN1, a distinct 5′-to-3′ exonuclease that can also digest past an ICL, confers exquisite sensitivity.^35,39^ Taking advantage of this redundancy, we used CRISPR-Cas9 genome engineering to knock out SNM1A in FAN1-deficient patient-derived fibroblasts. We generated two single-cell clones carrying compound heterozygous mutations in SNM1A with no detectable SNM1A protein (**Figures S6C-D**). Both clones were much more sensitive to MMC than the FAN1-deficient parental line (**Figure S6F**), and we used clone #2 for subsequent experiments.

To validate the cell line, we complemented *FAN1^mut^;SNM1A^KO^* cells with SNM1A^WT^, which rescued MMC sensitivity (**Figure S6G**). Overexpression of SNM1A may itself impair cell fitness, which could explain why complementation with SNM1A in the *FAN1^mut^;SNM1A^KO^* double mutant background did not restore resistance fully to the level of the *FAN1^mut^* parental line (**Figure S6G-H**). Nevertheless, the rescue provided a sufficient window in which to assess complementation. We therefore tested the MMC sensitivity of *FAN1^mut^;SNM1A^KO^* cells complemented with SNM1A^IBM-4A^. SNM1A^IBM-4A^ restored MMC resistance to the same level as SNM1A^WT^, suggesting additional regions may mediate SNM1A activity during ICL repair (**Figure 5C**).

Like SLX4, SNM1A has an N-terminal UBZ domain. Located C-terminal to the IBM and UBZ domains, it also contains a PIP box that has been implicated in double-strand break and ICL repair (**Figure 5A**).^54,55^ We therefore tested whether these domains contribute to ICL repair. As with the SNM1A^IBM-4A^ mutant, cells complemented with SNM1A^UBZ-2C>2A^ or SNM1A^PIPmut^ mutant constructs alone restored MMC resistance to the same level as SNM1A^WT^ and SNM1A^IBM-4A^ (**Figure 5C**). We then generated double-mutant constructs, SNM1A^IBM-4A^;SNM1A^UBZ-2C>2A^, SNM1A^IBM-4A^;SNM1A^PIPmut^, and SNM1A^UBZ-2C>2A^;SNM1A^PIPmut^. Complementation with any of the double-mutant constructs partially rescued MMC sensitivity (**Figure 5D).** Finally, expression of a triple mutant, SNM1A^IBM-4A^;SNM1A^UBZ-2C>2A^;SNM1A^PIPmut^, largely failed to rescue MMC sensitivity (**Figure 5D**). All constructs were expressed at comparable levels except SNM1A^IBM-4A^ and SNM1A^IBM-4A^; SNM1A^UBZ-2C>2A^, which were still expressed at levels greater than endogenous SNM1A, indicating that the phenotypes are unlikely to reflect insufficient protein expression (**Figure 5F**). These results suggest that three regions of SNM1A, the IBM, the UBZ domain, and the PIP box, act redundantly to support its ICL repair activity in this cell line.

To confirm that mutating the PIP box reflects loss of PCNA binding specifically, we performed a yeast two-hybrid assay pairing PCNA with SNM1A^WT^, SNM1A^IBM-4A^, and SNM1A^PIPmut^. Only SNM1A^PIPmut^ abolished the interaction (**Figures 5G**). Together, these data indicate that SNM1A requires interactions with both FANCI and PCNA for its function in ICL repair.

## Discussion

How nucleases are recruited to an interstrand crosslink remains one of the least understood steps in the Fanconi anemia pathway. The unhooking incisions are irreversible and, if misplaced, could be a source of genome instability. The pathway must therefore solve two problems at once: bringing nucleases to the lesion and ensuring that they act nowhere else. Here we identify a mechanism that addresses both (**Figure 6**). A newly defined nuclease-binding domain (NBD) in FANCI makes direct contacts with a FANCI binding motif (IBM), a short linear motif (SLiM) in SLX4 and SNM1A. Full ICL repair also requires a ubiquitin-dependent arm, which we tested from each side separately: the FANCI ubiquitination site (K523) and the ubiquitin-binding zinc-finger (UBZ) domains of SLX4 and SNM1A. Because FANCI ubiquitination is damage-inducible, this requirement provides a regulatory step that restricts nuclease engagement to sites of damage. For FANCI and SLX4, neither arm alone accounts for full function, and losing both abolishes it. SNM1A requires a third arm, PCNA binding.

**Figure 6.**
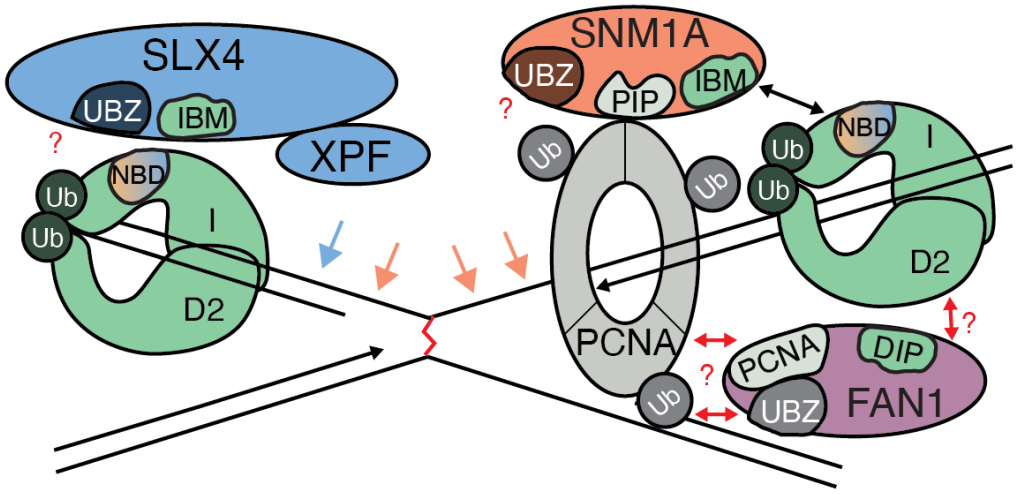
Model of nuclease recruitment during FA pathway–mediated ICL repair. Following loading of the ID2 heterodimer (green; FANCI = I, FANCD2 = D2) and its ubiquitination at an ICL (red DNA lesion), the scaffold SLX4 is recruited through a direct protein–protein interaction between its newly identified FANCI-binding motif (IBM) and the nuclease-binding domain (NBD) of FANCI. SLX4 in turn brings the endonuclease XPF, which generates the first incision (blue arrow, 5′ to the ICL). The nuclease SNM1A can likewise be recruited to an ICL through its IBM (FANCI binding), and its PIP box (PCNA binding), allowing it to digest DNA across the ICL (orange arrows). In addition to this protein–protein interaction network, the UBZ domains of both SLX4 and SNM1A and the monoubiquitination site K523 of FANCI are required for full ICL repair. Although not tested here, the UBZ domains may bind ubiquitinated FANCI, ubiquitinated PCNA, or an unidentified factor present at the ICL. FAN1 is proposed to interact with FANCD2 through its FANCD2-interacting peptide (DIP) and with PCNA through its PIP box and would be able to digest DNA across the ICL in a manner similar to SNM1A (orange arrows). We note that the ICL-containing DNA depicted here does not fully represent the substrates that XPF, SNM1A, or FAN1 recognize. XPF can incise either at a single-stranded–double-stranded DNA transition or at a reversed fork, as shown in the *Xenopus* system. Whether the indicated nuclease bind to the same or different ID2 molecules is unknown.

There is remarkable symmetry between the FANCI–SLX4 and FANCI–SNM1A interactions. Both SLiMs contain conserved residues that make electrostatic and hydrophobic contacts with the same interface of FANCI. Because multiple ID2 molecules may be present at a single crosslink^43^, SLX4 and SNM1A could compete for binding to one ID2 module or each engage a separate clamp. Competition could impart an ordered sequence of events that ensures proper ICL unhooking. Our results further establish SNM1A as a bona fide ICL nuclease that binds the ID2 DNA recognition platform directly to facilitate ICL repair, and they support a two-step model for nucleolytic unhooking in which SLX4-XPF generates the first incision and SNM1A or FAN1 then digests across the crosslink.

We show a requirement for FANCI K523 during ICL repair. We have previously determined that cells expressing this mutant exhibited only mild phenotypes, which we interpreted as FANCI monoubiquitination being of secondary importance to FANCD2 monoubiquitination, where the FANCD2-K561R mutant has a catastrophic impact on ICL repair and MMC sensitivity.^18^ Our new findings suggest an alternative explanation for the more mild sensitivity. FANCI contributes to nuclease recruitment through two parallel mechanisms, and so the K523R mutation alone is buffered by an intact NBD. Only when both are disrupted, as in our study, does loss of FANCI function become apparent. We therefore propose distinct functions for the two ID2 subunits: FANCD2-Ub is required to lock the ID2 clamp onto DNA, while FANCI serves as a recruitment platform for nucleases. FANCD2 may also contribute to redundancy in nuclease-recruitment, given its reported role in bringing FAN1 to ICLs.

We have also identified a requirement for the UBZ domains of SLX4 and SNM1A in ICL repair. Our results in *Xenopus* egg extracts indicate that the UBZ domain of SLX4 is not required for its recruitment to DNA, suggesting that it may instead be needed for SLX4-XPF positioning or nuclease activity. Because ubiquitination at an ICL is damage-inducible, nucleases may be activated only in the presence of damage, limiting their potential to cleave undamaged DNA.

While the exact ubiquitin moiety recognized by the UBZ domains of SLX4 and SNM1A remains to be determined, we propose several possibilities. Given the requirement for FANCI K523 in ICL repair, one possibility is that the UBZ domains directly recognize monoubiquitinated FANCI; however, this model has several limitations. Current structures of ubiquitinated ID2 show the hydrophobic patch of ubiquitin, which UBZ domains canonically recognize, buried within the dimer interface. A transitional or alternative ID2 conformation that exposes this patch upon UBZ engagement may therefore exist but has yet to be captured by structural approaches. Additionally, our *Xenopus* data indicate that loss of the UBZ does not affect recruitment, whereas if FANCI ubiquitination preceded nuclease recruitment, we would expect the UBZ to be required for it. However, FANCI ubiquitination in *Xenopus* extracts is less efficient than in mammalian cells during ICL damage induction, so a requirement for FANCI-Ub could be masked in this system. Alternatively, given that SNM1A interacts with PCNA for complete ICL repair and that SLX4 can bind ubiquitinated PCNA in other repair pathways^50,51^, the UBZs may instead bind ubiquitinated PCNA at an ICL. Lastly, they may recognize a ubiquitinated factor at the lesion that remains to be identified. Further biochemical work will be needed to define what the UBZs recognize and how that recognition affects pathway function.

The contribution of SNM1A’s PIP box to ICL repair was unexpected. Although ubiquitinated PCNA has been implicated in ICL repair, no direct connection with the FA pathway has been identified.^56^ Furthermore, the fate of replication-associated PCNA during p97-mediated unloading of the stalled replisome is unknown.^57^ PCNA may remain with the lagging-strand machinery, or new PCNA may be loaded after replisome unloading.^58,59^ Whether SNM1A binding to PCNA permits processive 5′ to 3′ digestion past the ICL is an open question, well suited to future single-molecule studies.

The recruitment and regulation of FAN1 remain open questions. FAN1 interacts with FANCD2, and both its UBZ and SAP domains are important for its localization to psoralen ICL stripes.^35,36^ However, several points remain unresolved: the interface through which FAN1 engages FANCD2, whether its UBZ domain associates with ubiquitinated ID2, and how FAN1 recruitment is coordinated with the SLX4–FANCI and SNM1A–FANCI interactions described here.

### Limitations

Our data indicate that SNM1A and SLX4 interact with the same interface on FANCI. While we have confirmed these interactions in yeast two-hybrid assays, we have not performed biophysical assays to demonstrate direct binding and determine the affinity of each protein for FANCI. Such experiments would help address whether SNM1A and SLX4 are likely to compete for FANCI binding, and whether such competition dictates the order of incision. Additionally, although disrupting the UBZ domain of SLX4 diminishes repair activity in *Xenopus* and confers MMC sensitivity in human cells, our *Xenopus* data indicate no accompanying recruitment defect. The UBZ domains may therefore affect placement of the nuclease or its activity at ICLs rather than the recruitment, a possibility we have not tested directly. We also cannot confirm that the SLX4 or SNM1A UBZ domains bind FANCI-Ub directly, as we were unable to test these constructs in combination: the FANCI K523 and UBZ requirements could reflect a single ubiquitination event, with the UBZ domains reading FANCI-Ub, or two independent events. Finally, we could not test SNM1A in the *Xenopus* egg extract system, owing to the difficulty of simultaneously depleting SNM1A and FAN1 from extracts. Future studies could extend to the *Xenopus* system to test how the SNM1A and FAN1 mutants identified here affect ICL repair and nuclease recruitment.

## Competing Interest Statement

J.C.W. is a co-founder of MOMA Therapeutics, in which he has a financial interest. Other authors declare no competing interest.

## Acknowledgments

We thank the members of the Smogorzewska lab for comments and suggestions. A.S. and B.A.H are grateful to Titia de Lange, Jiayi Fan, Xiaolan Zhao, and Fred Cross for experimental suggestions and reagents. We acknowledge the staff of the Flow cytometry resource center at the Rockefeller University and Wouter Hoogenboom and Meira van der Neut (Hubrecht Institute) for help with protein purification. This work was, in part, supported by the NIH grant R01 GM140400 and the Anderson Center for Cancer Research to A.S.; NIH grant HL098316 to J.C.W.; NIH Medical Scientist Training Program grant under award to the Weill Cornell/Rockefeller/Sloan Kettering Tri-Institutional MD-PhD Program T32GM152349 (BAH); the NSF grant DGE 2140743 (E.W.S.); the Charles H. Revson Foundation Fellowship (C.L.W.M.), and an ERC Consolidator Grant (ERCCOG 101003210-XlinkRepair) ( P.K.); J.C.W. is an American Cancer Society Research Professor and a member of the Howard Hughes Medical Institute. The lab of P.K. is part of the Oncode Institute, which is partly financed by The Dutch Cancer Society (KWF).

## Supplemental Data

**Figure S1.**
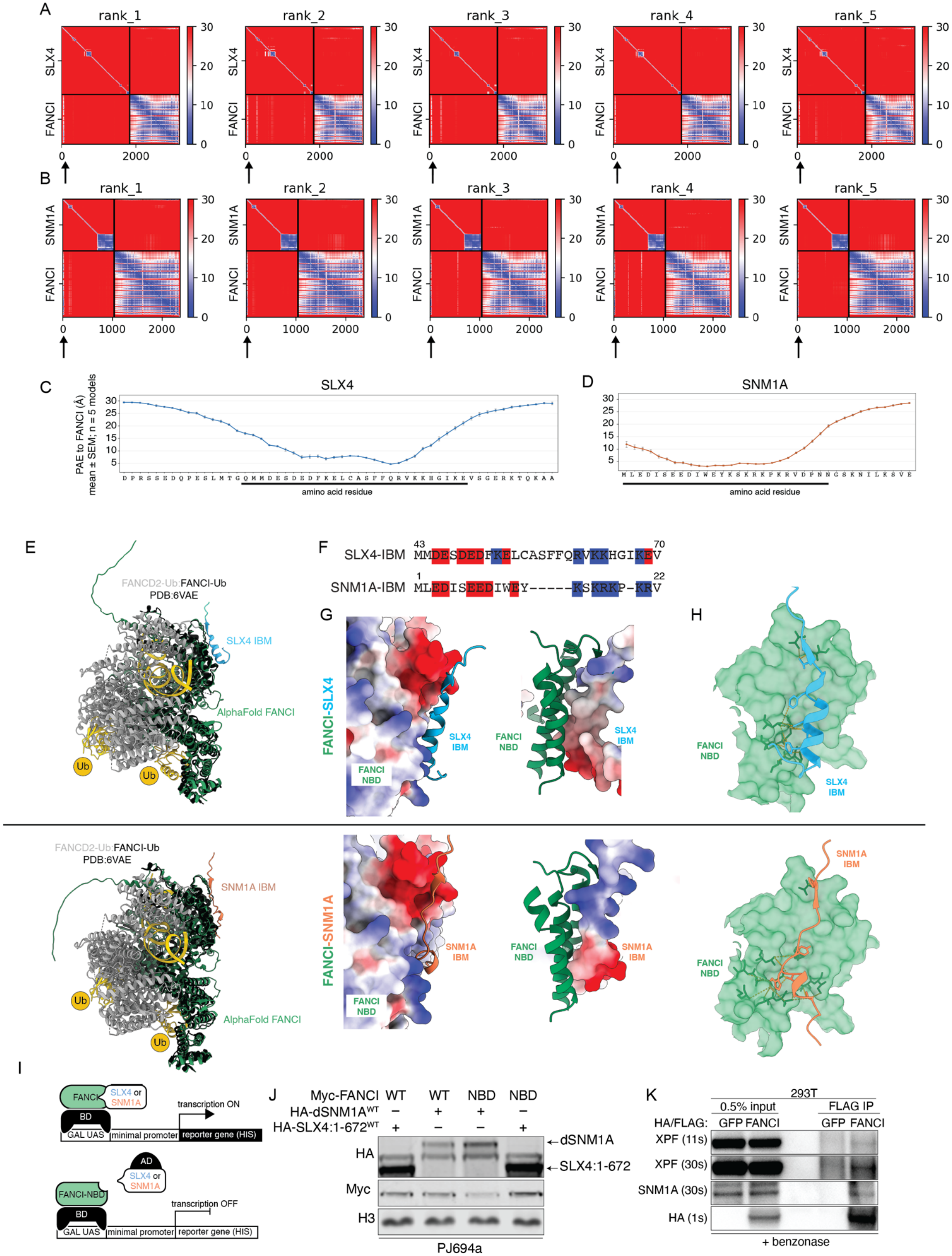
FANCI is predicted to interact with SLX4 or SNM1A, related to Figure 1. **(A, B)** Predicted aligned error (PAE) plots for AlphaFold models between FANCI-SLX4 (A) or FANCI-SNM1A (B). Arrow indicates the predicted NBD-IBM interaction at the N-terminal region of SLX4 or SNM1A. **(C,D)** The average predicted aligned error value across all five models for the indicated amino acids of SLX4 (C) or SNM1A (D) interacting with FANCI. Region of high confidence PAE (low score) identified as the IBM is indicated by the black box. **(E)** AlphaFold model of FANCI and either SLX4 IBM (top, blue) or SNM1A IBM (bottom, orange). AlphaFold modeled FANCI is aligned to the FANCI chain (black) of the cryoEM structure of ubiquitinated FANCI-FANCD2. FANCI is nearly identical in these models to the actual structure (RMSD FANCI-FANCI in SLX4 model = 2.5 Å; RMSD FANCI-FANCI in SNM1A model = 2.4 Å). DNA and ubiquitin moieties are indicated in gold. **(F)** Pairwise alignment of the IBD sequences of SLX4 and SNM1A. Charged residues are highlighted in red (acidic) and blue (basic). **(G)** AlphaFold modeling of FANCI-SLX4 (top, blue) or FANCI-SNM1A (bottom, orange) with electrostatic charge indicated on the surface. Left shows the charge of the FANCI NBD surface while right shows the IBM surface of either SLX4 (top) or SNM1A (bottom). **(H)** AlphaFold modeling of FANCI-SLX4 (top, blue) or FANCI-SNM1A (bottom, orange) with hydrophobic interactions indicated. **(I)** Schematic depicting yeast two-hybrid assay setup. **(J)** Immunoblot from yeast transfected with the indicated constructs in Figure 1D. SLX4 or SNM1A are indicated in the HA signal. **(K)** Anti-FLAG immunoprecipitation of HA/FLAG-tagged FANCI, immunoblotted for co-precipitating endogenous XPF and SNM1A.

**Figure S2.**
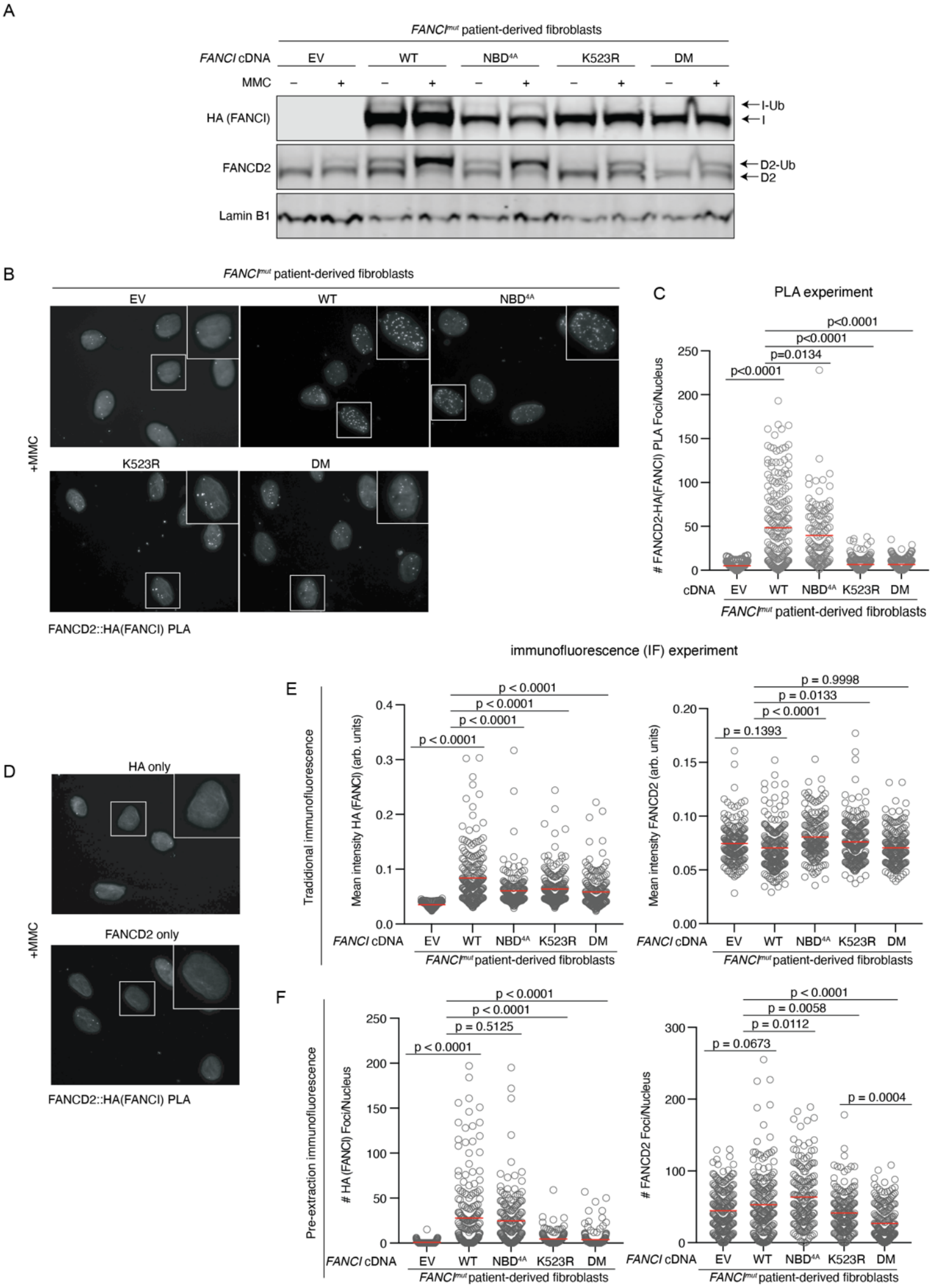
FANCI ubiquitination stabilizes ID2 chromatin loading, related to Figure 2. **(A)** Immunoblot from complemented *FANCI^mut^* patient-derived fibroblasts with or without 24 hours 1µM MMC treatment. Ubiquitinated and non-ubiquitinated FANCI and FANCD2 are indicated. **(B)** Representative images from FANCD2:HA(FANCI) PLA in *FANCI^mut^* patient-derived fibroblasts treated with 1µM MMC. A representative nucleus is shown as an inset. **(C)** Quantification of PLA shown in Figure S3B. Mean is shown as red bar and one-way ANOVA was used for statistical analyses. **(D)** Representative images of single antibody (HA or FANCD2) controls for PLA experiment in Figure S3B. A representative nucleus is shown as an inset. **(E)** Mean fluorescence intensity for HA/FANCI (left) or FANCD2 (right) in the complemented *FANCI^mut^* patient-derived fibroblasts treated with 1µM MMC without Triton X-100 pre-extraction. Mean is shown as red bar and one-way ANOVA was used for statistical analyses. **(F)** Number of foci per nucleus for HA/FANCI (left) or FANCD2 (right) in the complemented *FANCI^mut^* patient-derived fibroblasts treated with 1µM MMC with Triton X-100 pre-extraction. Mean is shown as red bar and one-way ANOVA was used for statistical analyses.

**Figure S3.**
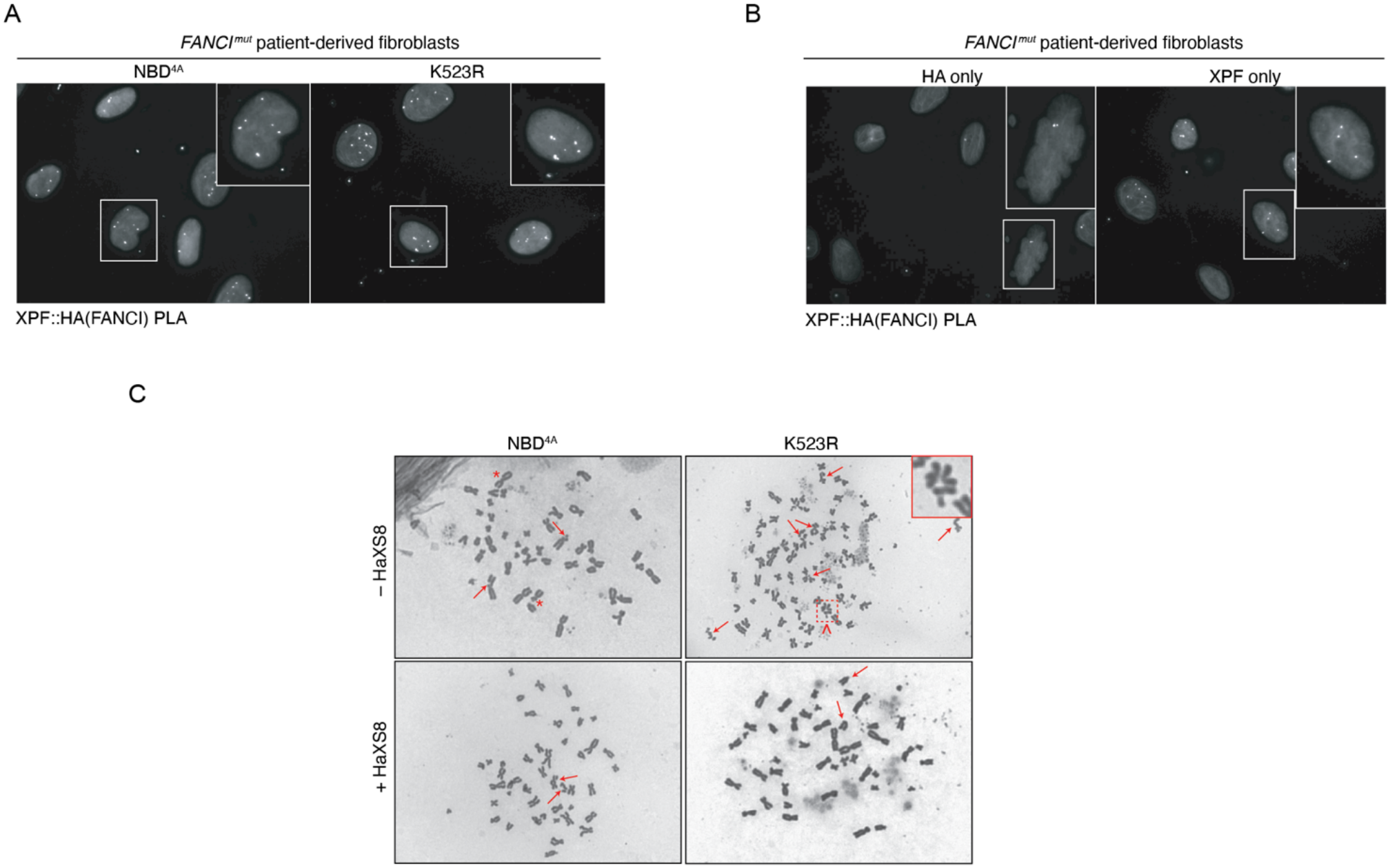
FANCI mutants abrogate proximity with XPF, related to Figure 2. **(A)** Representative images from proximity ligation assay (PLA) between XPF and HA-tagged FANCI in Figure 2B in indicated complemented *FANCI^mut^* patient-derived fibroblasts. A representative nucleus is shown as an inset. **(B)** Representative images of single antibody (HA or XPF) controls for PLA experiment in Figure 2B. A representative nucleus is shown as an inset. **(C)** Representative images for metaphases quantified in Figure 2E. Gaps are notated with asterisks, breaks with arrowheads, and radial chromosomes with arrows. Insets depict radial chromosomes if detected in the specific metaphase.

**Figure S4.**
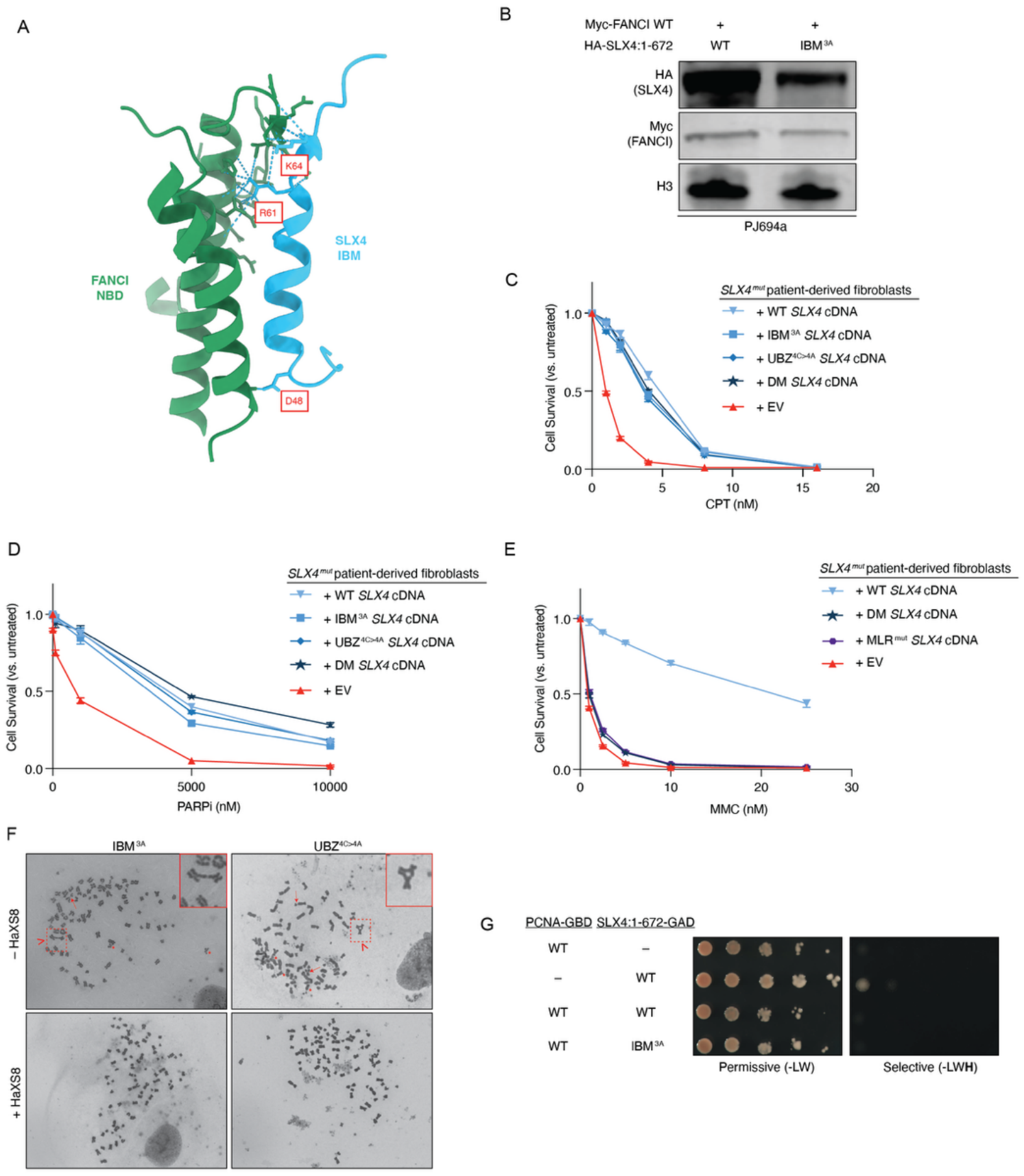
The SLX4 IBM is required for ICL repair, related to Figure 3. **(A)** AlphaFold modeling of the mutated residues in the SLX4^IBM-3A^ mutant (red), contacted residues with FANCI are indicated. **(B)** Immunoblot from yeast transfected with the indicated constructs in Figure 3B. **(C)** Survival of complemented SLX4^mut^ patient-derived fibroblasts across increasing doses of CPT. n = 2 biological replicates. Error bars are standard error mean. **(D)** Survival of complemented SLX4^mut^ patient-derived fibroblasts across increasing doses of olaparib. n = 2 biological replicates. Error bars are standard error mean. **(E)** Survival of complemented SLX4^mut^ patient-derived fibroblasts across increasing doses of MMC. n = 3 biological replicates. Error bars are standard error mean. **(F)** Representative images for metaphases quantified in Figure 3F. Gaps are notated with asterisks, breaks with arrowheads, and radial chromosomes with arrows. Insets depict radial chromosomes if detected in the specific metaphase. **(G)** Yeast two-hybrid assay with yeast transformed with GBD-PCNA and either GAD-SLX4:1-672 WT or IBD^3A^ mutant. All constructs were assessed for autoactivation by co-transformation with the complementary tagged empty vector. Yeast was spotted on permissive (SD; -LW) and selecting (SD; -LWH) in 1:10 dilutions.

**Figure S5.**
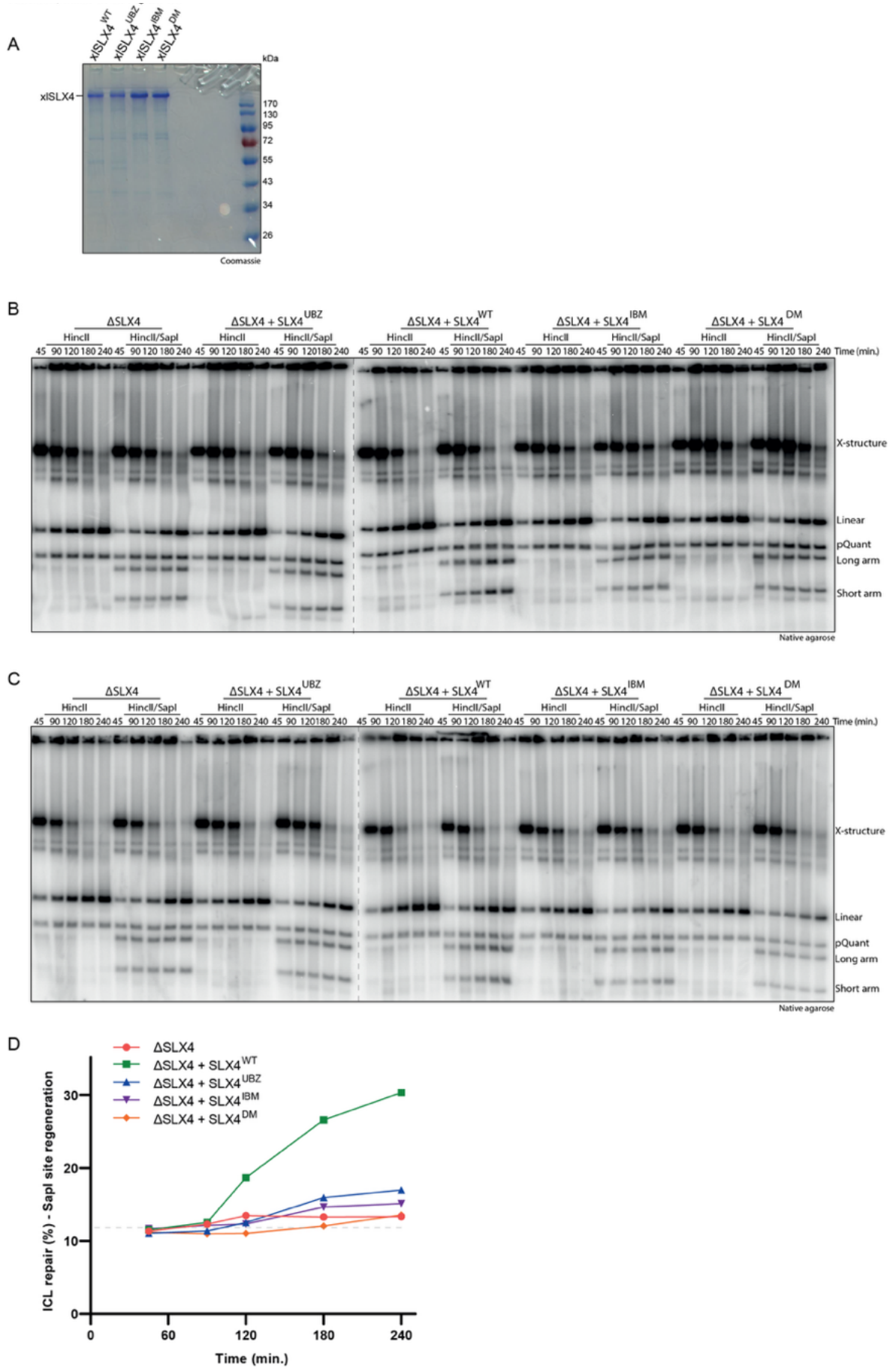
Recombinant xlSLX4 purification from insect cells and ICL repair in *Xenopus* egg extracts, related to Figure 4. **(A)** Purified xlSLX4 wildtype and mutants were analyzed by SDS-PAGE and stained with Coomassie brilliant blue. kDa, molecular weight marker. **(B)** Gels from ICL repair assay described and quantified in Figure 4D. Repair intermediates of pICL replication reactions in ΔSLX4, ΔSLX4 + SLX4^WT^ or SLX4^UBZ^ or SLX4^IBM^ or SLX4^DM^ egg extracts were digested with HincII, or HincII and SapI, and separated on agarose gel. The different digestion products are indicated. **(C)** Gels of duplicate ICL repair assay as described in Figure 4D and S5B. **(D)** The absolute ICL repair efficiency of duplicate experiment in S5C is plotted. Repair was calculated based on the regeneration of the SapI recognition site. Dotted line indicates SapI fragments from contaminating uncrosslinked plasmid present in pICL preparations.

**Figure S6.**
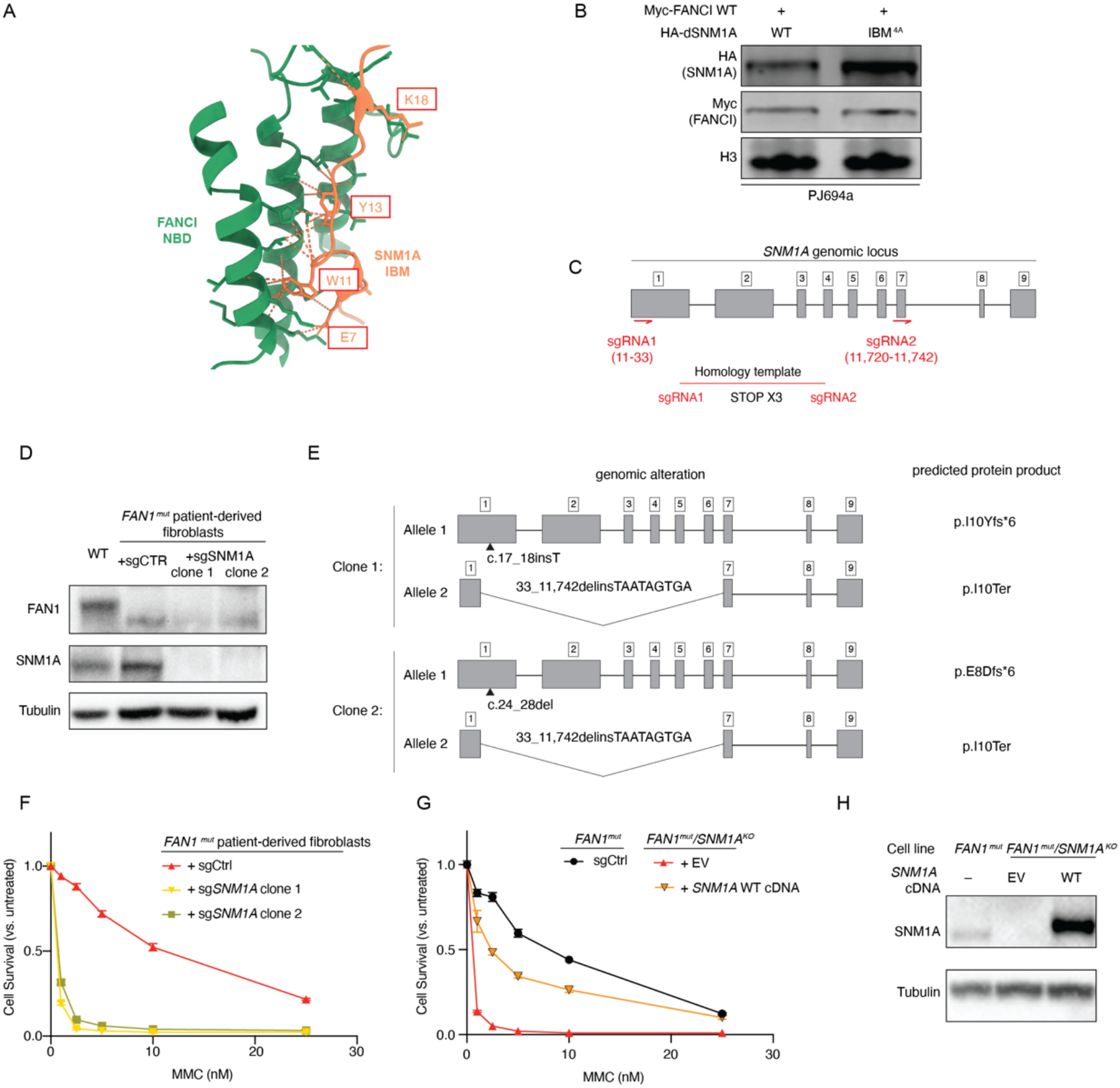
SNM1A IBD, UBZ, and PIP domains are required for ICL repair, related to Figure 5. **(A)** AlphaFold modeling of the mutated residues in the SNM1A^IBM-4A^ mutant (red), contacted residues with FANCI are indicated. **(B)** Immunoblot from yeast transfected with the indicated constructs in Figure 5B. **(C)** Scheme for CRISPR RNP to knockout *SNM1A*. Two guides were co-nucleofected in the presence of a homology template. **(D)** Immunoblot of wild-type BJ fibroblasts (WT) and FAN1^mut^ patient-derived fibroblasts following CRISPR RNP delivery with an sgRNA targeting a control locus (CTR) or SNM1A. Two SNM1A knockout clones, confirmed by genotyping, are shown. **(E)** Schematic depicting the compound heterozygous mutations in *SNM1A* in the two clones used in Figure 5. Both genomic and protein products are indicated for each allele. **(F)** Survival of FAN1^mut^ patient-derived fibroblasts after CRISPR RNP treatment and clonal selection, across increasing doses of MMC. A clone derived with a non-targeting control sgRNA (CTR) and the two SNM1A knockout clones from (C) are shown. n = 2 biological replicates. Error bars are standard error mean. **(G)** Survival of WT-complemented FANCI^mut^/SNM1A^KO^ patient-derived fibroblasts across increasing doses of MMC. n = 2 biological replicates. Error bars are standard error mean. **(H)** Immunoblot of parental FAN1^mut^ fibroblasts and EV- and WT-complemented FAN1^mut^/SNM1A^KO^ patient-derived fibroblasts.

## Methods

### Cell Culture

Transformed *FANCA^mut^, SLX4^mut^*, *FANCI^mut^,* and *FAN1^mut^* fibroblasts were grown from the International Fanconi Anemia Registry (IFAR) biobank at The Rockefeller University and have been previously published.^31,34^ Briefly, primary fibroblasts derived from human skin were transformed with HPV16 E6/E7 and catalytic subunit of human telomerase (hTERT) by lentiviral transduction (described below). Transformed fibroblasts were maintained in DMEM supplemented with 15% (v/v) FBS, 1X GlutaMAX, and 100 U/mL penicillin-streptomycin. Complemented fibroblast cell lines were maintained in 1 µg/mL-containing medium as described above. 293T cells were maintained in DMEM supplemented with 10% (v/v) FBS, 1X non-essential amino acids, 1X GlutaMAX, and 100 U/mL penicillin-streptomycin.

### Transient Transfections and Transductions

For transient transfection, 5 × 10^6^ 293T cells were plated the day before transfection. DNA vectors were transfected into cells with TransIT 293 transfection reagent (Mirus Bio) according to the manufacturer’s protocol. Media was changed the following day, and cells were harvested 48 hours after transfection. cDNAs were delivered by retroviral or lentiviral transduction after packaging in 293T cells. To package virus, 5 × 10^6^ 293T cells were plated the day before transfection. DNA and viral packaging vectors were transfected into cells with TransIT 293 transfection reagent (Mirus Bio) according to the manufacturer’s protocol. Media was changed the next day. Viral supernatant was harvested and filtered (0.45 μM) at 24, 36, and 48 hrs post-transfection. Target cells were infected twice, 12 hours apart, with viral supernatants supplemented with 4 μg/mL polybrene. Media was changed the following day. For SNM1A complementation, the 3 collections of virus-containing medium were pooled and concentrated using Lenti-X Concentrator (Takara Biosciences) according to the manufacturer’s instructions. The entire viral titer was resuspended in medium and used to infect all cells at once. Two days after infection, stably expressing cells were selected with the appropriate agent (puromycin (2 μg/ml), hygromycin (100 μg/ml), blasticidin (600 μg/ml), neomycin (600 μg/ml)). Cell lines were validated by immunoblotting.

### CRISPR-Cas9 Knockout

crRNA and fluorescently-labelled tracrRNAs were mixed in equimolar concentrations to a final duplex concentration of 100 μM (N-terminal crRNA: CCATCTGTTGCTTTTTCAAC, C-terminal crRNA: CGCTTTGTCCAGTGGCTGAAGC), heated at 95C for 5 minutes and cooled to room temperature. Ribonucleoprotein delivery of Cas9 complexed to the annealed guide RNA was done using Lonza P3 Primary Cells-Nucleofector Reagent (Lonza) with a homology template generated by geneblock (Twist Biosciences). Cells were single cell cloned and screened for knockout of endogenous SNM1A by immunoblotting and Sanger sequencing.

The following geneblock was used as a homology template: (AAATGGAATAGCAGGTGTTGTCAGGTACAAGGTTTGTAGCTTGCCAATATGTTCATTACCAACACTGCAGATTCCCATTGAGTTGGTGGGGGTTTTGTTACCTTTGTTTTTTTTCTCAGCAAAATAATTCTATAACTTTTTGTTTGTGACAAGAAATGGACTTTCAGTTTACTTAAGATTAATACTTCTTGAATGATAAAATCATTTTGCCATGTTAGAAGACATTTCCGAAGAAGACTAATAGTGACATTGGTTCACCTTCTCCCAATGATGCAAATTAATTTTAAGGTAAGCATTCAAGAGATATGTCTTTTAGGATGAACAAAAAAGGTAATCTGATTATTTTAAGCTTCATTTAACTTAGAGGAATTCAATTATAATAGAGTCACCCATAGTAAAATTTGCCCTAGACAATCTTTTAAGAGGAATTTTAAATGTTCATAGTTTTTCTAGATGTGCAACTCTGTAGAGTAATTCATATGCCCACCAGAAGTTTAGGA).

### PCR and reverse transcription

PCR reactions were performed using Taq DNA polymerase (Qiagen), Phusion High Fidelity PCR Master Mix with GC buffer (Thermo Fisher Scientific), and PCR SuperMix High Fidelity (Invitrogen, Thermo Fisher Scientific) according to the manufacturers’ protocols. Total mRNA was extracted using the RNeasy Plus kit (Qiagen), followed by Superscript III reverse transcriptase to generate cDNA (Invitrogen).

### Plasmid generation and mutagenesis

All cDNA used in plasmid generation was obtained by reverse transcription of total mRNA extracted from WT BJ fibroblasts using the RNeasy Plus kit (Qiagen). cDNA was amplified with primers containing attB overhangs and cloned into pDONR223 with BP Clonase II Enzyme Mix (Invitrogen). Site directed mutagenesis of pENTR clones was performed with Agilent QuikChange kits according to manufacturer’s protocol (Agilent). pENTR derivatives were screened for intended mutations by Sanger sequencing (Azenta GENEWIZ) and cloned into pCMV lentiviral destination vectors (*FANCI*) or pMSCV retroviral destination vectors (*SLX4, SNM1A*) using the LR clonase II Enzyme Mix (Invitrogen). Reactions were transformed into chemically competent DH5-α or Stlb3 *E. coli* cells and plated onto Luria-Bertani (LB)/agar plates with the appropriate bacterial selection (spectinomycin (50 μg/mL) or ampicillin (100 μg/ml)). Clones were screened by Sanger sequencing (Aztena GENEWIZ) and correct clones were maxi-prepped for tissue culture use. For yeast two-hybrid vectors, Gibson HiFi primers were designed for recombination and employed (NEB).

### Immunofluorescence

5 × 10^5^ cells were seeded on gelatinized coverslips 48 hours before harvest. 24 hours before harvest, cells were treated with 1 µM MMC (Millipore) when indicated. On the day of harvest, coverslips were rinsed 3x in PBS, and fixed in 3.7% (v/v) formaldehyde in PBS at RT for 10 minutes. Coverslips were subsequently washed and permeabilized in 0.5% (v/v) Triton X-100 in PBS. For chromatin-bound FANCI, FANCD2, and SLX4/XPF, cells were rinsed 3x in PBS, then pre-extracted in ice cold 0.5% Triton-X-100 in PBS on ice for 10 minutes prior to fixation. Cells were blocked in either 5% (v/v) FBS in PBS or 3% BSA (w/v) in PBS at RT for 30 minutes. Primary antibodies were diluted 1:1000 in blocking buffer and incubated overnight at 4°C. Cells were washed 3x for 5 minutes with PBS and incubated in corresponding secondary antibodies (1:1000) for 1 hr at RT. Cells were washed 3x for 5 minutes with PBS and stained with DAPI (5 µg/mL) or Hoescht 33342 (1:10,000) for 15 minutes at RT. Cells were washed 3x for 5 minutes with PBS and coverslips were mounted on glass slides in Fluoromount-G (SouthernBiotech). Coverslips were imaged using a 63x oil immersion objective on an Axio Observer.A1 (Zeiss).

### Proximity ligation assay (PLA)

Cells were seeded and treated with MMC as described above. Coverslips were rinsed 3x with PBS and pre-extracted with ice cold 0.5% Triton X-100 in PBS on ice for 10 minutes, then fixed with 3% formaldehyde/2% sucrose in PBS, and blocked with DuoLink Blocking Reagent for 1 hr at RT. 50 µL of antibody diluted 1:1000 in DuoLink Antibody Dilution Solution was added to each well and incubated at 4°C overnight. Cells were washed 3x in PBS and incubated in antibody-coupled sense and anti-sense probes to detect the light chains of rabbit and mouse IgG, respectively, and the PLA reaction was conducted (DuoLink) according to the manufacturer’s protocol. Coverslips were mounted on glass slides in Fluoromount-G (SouthernBiotech) and imaged using a 63x oil immersion objective on an Axio Observer.A1 (Zeiss).

### Chromosome breakage analysis

1 × 10^6^ cells were seeded in 10-cm dishes 48 hours before harvest. 24 hours later, cells were treated with 0.5 µM HaXS8 (MedChem Express), and 10 minutes later treated with 25 nM MMC (for FANCI-complemented cells) or 10 nM MMC (for SLX4-complemented cells) (Millipore) with or without 0.5 µM HaXS8. Cells were arrested in metaphase in 0.1 µg/mL colcemid for 1.5 hours (Gibco), harvested by trypsinization, and swelled in 75 mM pre-warmed KCl for 15 minutes. Cells were fixed in 3:1 methanol:acetic acid and dropped onto wet slides and placed on a humidifier. Slides were baked for 1 hour on a slide warmer and stained with Giemsa stain (Gibco). Slides were imaged using a 63x oil immersion objective on an Axio Observer.A1 (Zeiss).

### Cell survival assays

3 × 10^5^ cells were seeded overnight in triplicate in 6-well plates and treated the next day with MMC, CPT, or PARPi at the indicated concentrations. For PARPi, drug-containing medium was replaced every 48 hours. Cells were grown for 4-5 days and passaged once at appropriate ratios. Once cells reached near confluence, they were counted using the Multisizer 4 Coulter Counter Analyzer (Beckman Coulter).

### Co-immunoprecipitation

Transiently transfected 293T cells (described above) were harvested 48 hours post-transfection. Cells were washed 1x with cold PBS, harvested by scraping, and spun at 500g for 10 mins at 4 °C. Cells were lysed in 1 mL of cold lysis buffer (50 mM Tris-HCl pH 7.5, 150 mM NaCl, 2mM MgCl2, 0.5% NP-40, 1X protease inhibitor (Roche, cOmplete EDTA-free), and 2 mg/mL N-ethylmaleimide). Cells were sonicated (4x 15A for 10-15 seconds) and treated with benzonase for 30 mins while rotating at 4°C. Lysates were centrifuged at 15,000g for 10 mins to remove debris. Input was collected. The supernatant was incubated with anti-FLAG M2 magnetic beads (Sigma-Aldrich) for 2 hours at 4C with rotation. Samples were washed 6x for 5 minutes in lysis buffer with rotation. Samples were heated for 10 minutes in 2x Laemmli buffer + beta-mercaptoethanol to elute and run on a 3-8% Tris-Acetate or 4-12% Bis-Tris SDS-PAGE gel. Membranes were subject to standard immunoblotting detection methods.

### Immunoblotting

Whole cell lysates were prepared by lysing 10,000 cells per microliter in 2x Laemmli buffer. DNA was sheared by sonication and samples were heated at 95C for 10 minutes. Proteins were separated by sodium dodecyl sulfate polyacrylamide gel electrophoresis (SDS-PAGE) on precast 3-8% Tris-Acetate or 4-12% Bis-Tris gels (Invitrogen). Membranes were blocked for 1 hr in 5% milk in TBST (10 mM Tris-HCl (pH=7.5), 150 mM NaCl, 0.1% Tween 20) and incubated in primary antibodies for 1-2 hrs at room temperature or overnight at 4 °C. Membranes were washed in TBST (3 × 10 minutes) then incubated with horseradish peroxidase (HRP)-conjugated secondary antibodies for 1 hr at room temperature. Membranes were in TBST (3 ×10 minutes) and detected by enhanced chemiluminescence using an Azure c300 imaging system or by fluorescence using a Licor imaging system.

### Yeast two-hybrid assay

*S. cerevisiae* PJ69-4a yeast strain (*MATa trp1*-*901 leu2*-*3*,*112 ura3*-*52 his3*-*200 gal4*Δ *gal80*Δ *LYS2*::*GAL1*-*HIS3 GAL2*-*ADE2 met2*::*GAL7*-*lacZ*) was a kind gift from Xiaolan Zhao’s lab. Yeast were transformed by lithium acetate transformation with the indicated plasmids and herring testis carrier DNA as described previously.^60^ Briefly, overnight saturated culture was diluted to an OD600 of 0.2 and grown until logarithmic phase (OD600 of 0.5-1.0). Yeast were pelleted, washed once with deionized water, once with 1X TE + LiOAc and resuspended in 1X TE + LiOAc at a concentration of 60 OD600 units per mL and incubated at 30 °C for 15 minutes. 50 µL of yeast and 300 uL of 40% PEG/1XTE/1XLiOAc were added to 200 ng of plasmid DNA with 15 µg of herring testes and incubated at 30 °C before subsequent heat shock at 42 °C for 20 minutes. Yeast were spun down, resuspended in deionized water and plated on permissive medium (SD; -LW) for 2-3 days at 30C. Colonies were picked and grown overnight in liquid medium, then spotted on selective medium (SD; -LWH) and permissive medium (SD; -LW) the following day in 1:10 dilutions using a multichannel pipette and grown for 2-3 days at 30C.

### Preparation of *Xenopus* egg extracts

The eggs of *Xenopus laevis* female frogs (aged more than 2 years, purchased from Nasco) were used for extract preparation. Nucleoplasmic extract (NPE) and high-speed supernatant (HSS) were prepared as previously described.^61^ All animal procedures were performed in accordance with national animal welfare laws and were reviewed by the Animal Ethics Committee of the Royal Netherlands Academy of Arts and Sciences (KNAW). All animal experiments were conducted under a project licence granted by the Central Committee Animal Experimentation (CCD) of the Dutch government and approved by the Hubrecht Institute Animal Welfare Body (IvD), with project licence number AVD80100202216633. Sample sizes were chosen on the basis of previous experience; randomization and blinding are not relevant to this study.

### DNA repair assay in Xenopus extracts

DNA replication and preparation of *Xenopus* egg extracts (HSS and NPE) were performed as described previously.^62–64^ Preparation of plasmid with a site-specific cisplatin ICL (pICL) and ICL repair assays were performed as described.^24,62,65^ Briefly, pICL was incubated with HSS containing 32P-a-dCTP for 20 min, following addition of two volumes of NPE (t = 0). Aliquots of replication reaction were stopped at various times with ten volumes of Stop Solution II (0.5% SDS, 10 mM EDTA and 50 mM Tris (pH 7.5)). Samples were incubated with proteinase K (0.5 mg/ml) for 1 h at 37 °C each. DNA was extracted using phenol/chloroform, ethanol-precipitated in the presence of glycogen (30 mg/ml) and resuspended in TE buffer. ICL repair was analysed by digesting 1 μl of extracted DNA with HincII, or HincII and SapI, separation on a 0.8% native agarose gel and quantification using autoradiography. Absolute ICL repair efficiency was calculated as described.^62^ For reconstitutions with SLX4 proteins, replication reactions were supplemented with approximately 4 nM of recombinant *Xenopus laevis* SLX4^WT^ or SLX4^UBZ^ or SLX4^IBD^ or SLX4^DM^.

### Antibodies and immunodepletions

To deplete *Xenopus* egg extracts of xlSLX4, one volume of Dynabeads Protein A beads (Thermo Fisher Scientific) was bound to 0.5 volumes a-SLX4 serum. The antibody used to deplete xlSLX4 was previously described.^32^ One and a half volumes of the antibody-coated beads were then mixed with one volume of pre-cleared HSS or NPE and incubated for 30 min at room temperature. Mock depletions were performed using non-specific immunoglobulin G from rabbit serum (Sigma-Aldrich). Depleted extracts were collected and immediately used for replication assays. The antibodies used to blot for xlFANCD2, xlFANCI, xlSLX4, xlXPF were previously described.^22,24,52^ (anti-FANCD2 at 1:6,000; anti-FANCI at 1:5,000; anti-SLX4 at 1:5,000; anti-XPF at 1:10,000). Histone H3 antibody was purchased from Abcam (ab1791) and used in 1:4,000 dilution.

### Plasmid pull-down

Plasmid pull-downs were performed as previously described.^66^ Briefly, streptavidin-coupled magnetic beads (Dynabeads M-280, Invitrogen; 6 μl per pull-down) were washed with 50 mM Tris (pH 7.5), 150 mM NaCl, 1 mM EDTA (pH 8) and 0.02% Tween-20. Biotinylated LacR was added to the beads (4 pmol per microlitre of beads) and incubated at room temperature for 45 min. The beads were washed with 10 mM HEPES (pH 7.7), 50 mM KCl, 2.5 mM MgCl2, 250 mM sucrose, 0.25 mg/ml BSA and 0.02% Tween-20 and resuspended in 40 μl of the same buffer. The bead suspension was stored on ice until needed. At indicated time points, 8 μl of the replication reaction was gently mixed with LacR–streptavidin Dynabeads. The suspension was incubated at 0 °C for 25 min. The beads were washed with 10 mM HEPES (pH 7.7), 50 mM KCl, 2.5 mM MgCl2, 0.25 mg ml−1 BSA, 100 mM NaCl and 0.5% Triton X-100. All residual buffer was removed and the beads were resuspended in 2× SDS sample buffer (150 mM Tris-HCl (pH 6.8), 5% SDS, 0.05% bromophenol blue and 20% glycerol). DNA-bound proteins were then resolved by SDS–PAGE and visualized by western blotting with the indicated antibodies.

### Recombinant protein expression and purification

Purification of xlSLX4^WT^ was previously described.^32^ Point mutations for xlSLX4^UBZ^ mutant were introduced in pDONR-FLAG-SLX4-strep using QuikChange site-directed mutagenesis (Agilent technologies). Baculovirus was produced using the BaculoDirect system following manufacturer’s protocol (Life Technologies). For xlSLX4^IBD^ and xlSLX4^DM^ a codon-optimized construct of full-length xlSLX4, carrying the respective mutations and including a N-terminal FLAG tag and a C-terminal Strep tag, was synthesized and cloned into pFastBac1 (Genscript). The resulting vectors were transformed into DH10Bac *Escherichia coli* competent cells for bacmid generation with the Bac-to-Bac system. Proteins were expressed in suspension cultures of *Spodoptera frugiperda* (Sf9) insect cells by infection with xlSLX4 viruses for 65 h. Cells from 150 ml culture were collected by centrifugation, resuspended in 6 ml lysis buffer (50 mM Tris pH 8.0, 250 mM NaCl, 0.1% NP-40, 5% glycerol, 0.4 mM PMSF, 1 tablet/10 ml Complete Mini EDTA-free Protease Inhibitor Cocktail (Roche)), and lysed by sonication. The soluble fraction obtained after centrifugation (20,000 × g for 20 min at 4°C) was incubated for 1 h at 4°C with 250 μl anti-FLAG M2 affinity gel (Sigma) that was pre-washed with lysis buffer. After incubation, the beads were washed with 40 ml wash buffer I (50 mM Tris pH 8.0, 250 mM NaCl, 0.1% NP-40, 5% glycerol, 0.4 mM PMSF) and subsequently with 30 ml wash buffer II (20 mM Tris pH 8.0, 200 mM NaCl, 0.1% NP-40, 5% glycerol, 0.1 mM PMSF, 10 μg/ml apropotin/leupeptin). The xlSLX4 protein was eluted in wash buffer II containing 100 μg/ml 3× FLAG peptide (Sigma). The protein was aliquoted, flash frozen and stored at −80°C. Biotinylated LacR protein was prepared as previously described.^67^

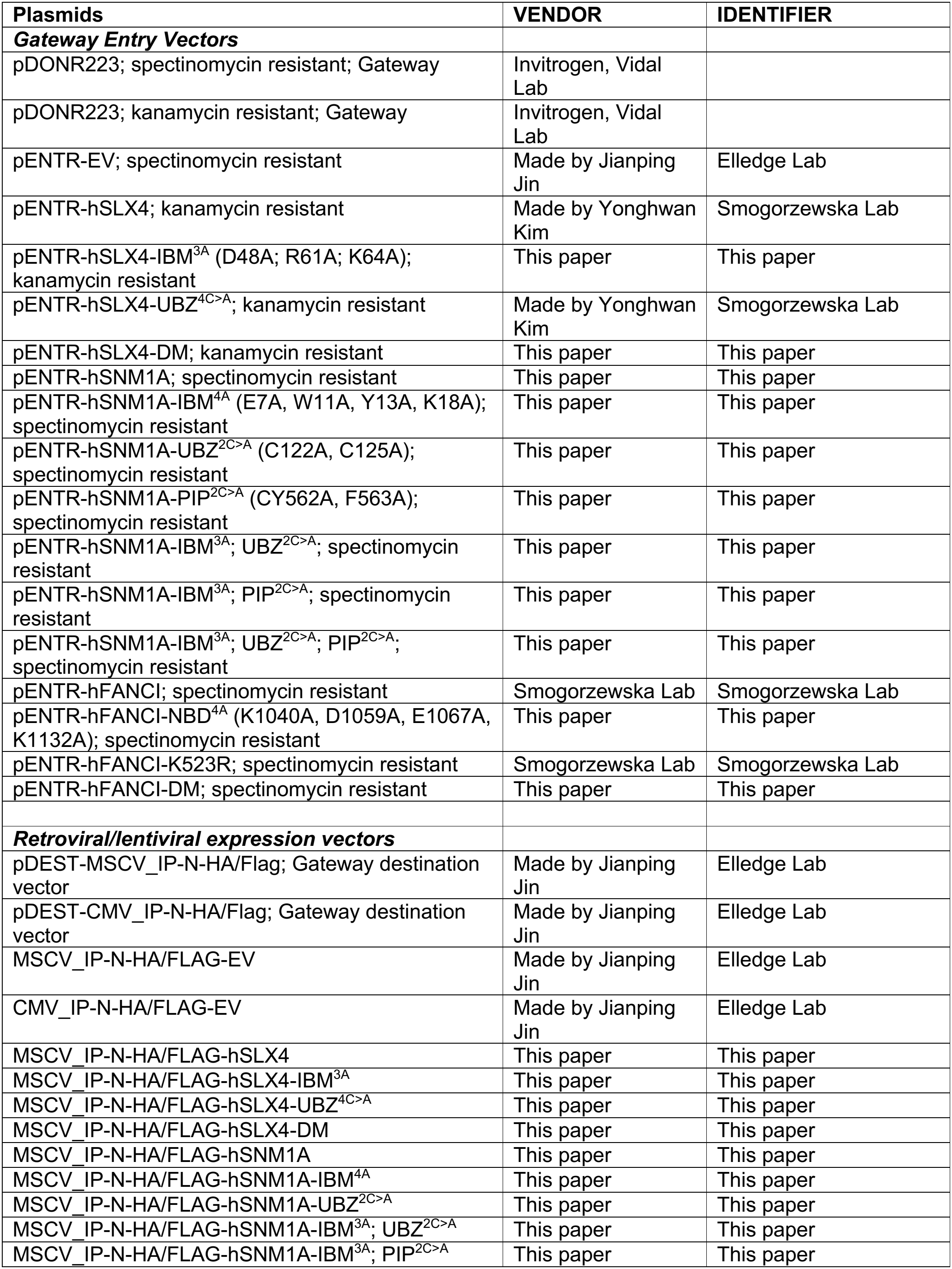
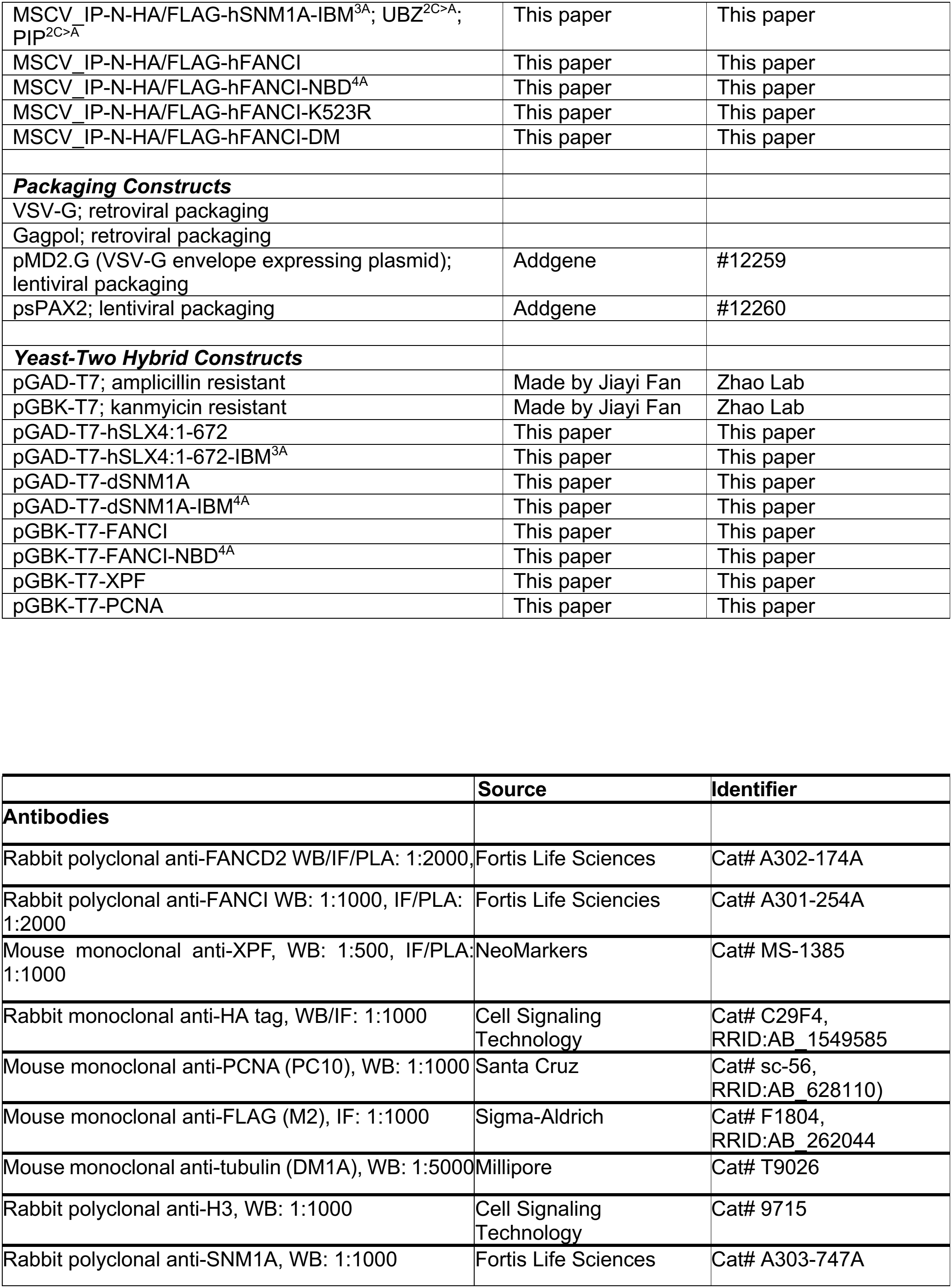
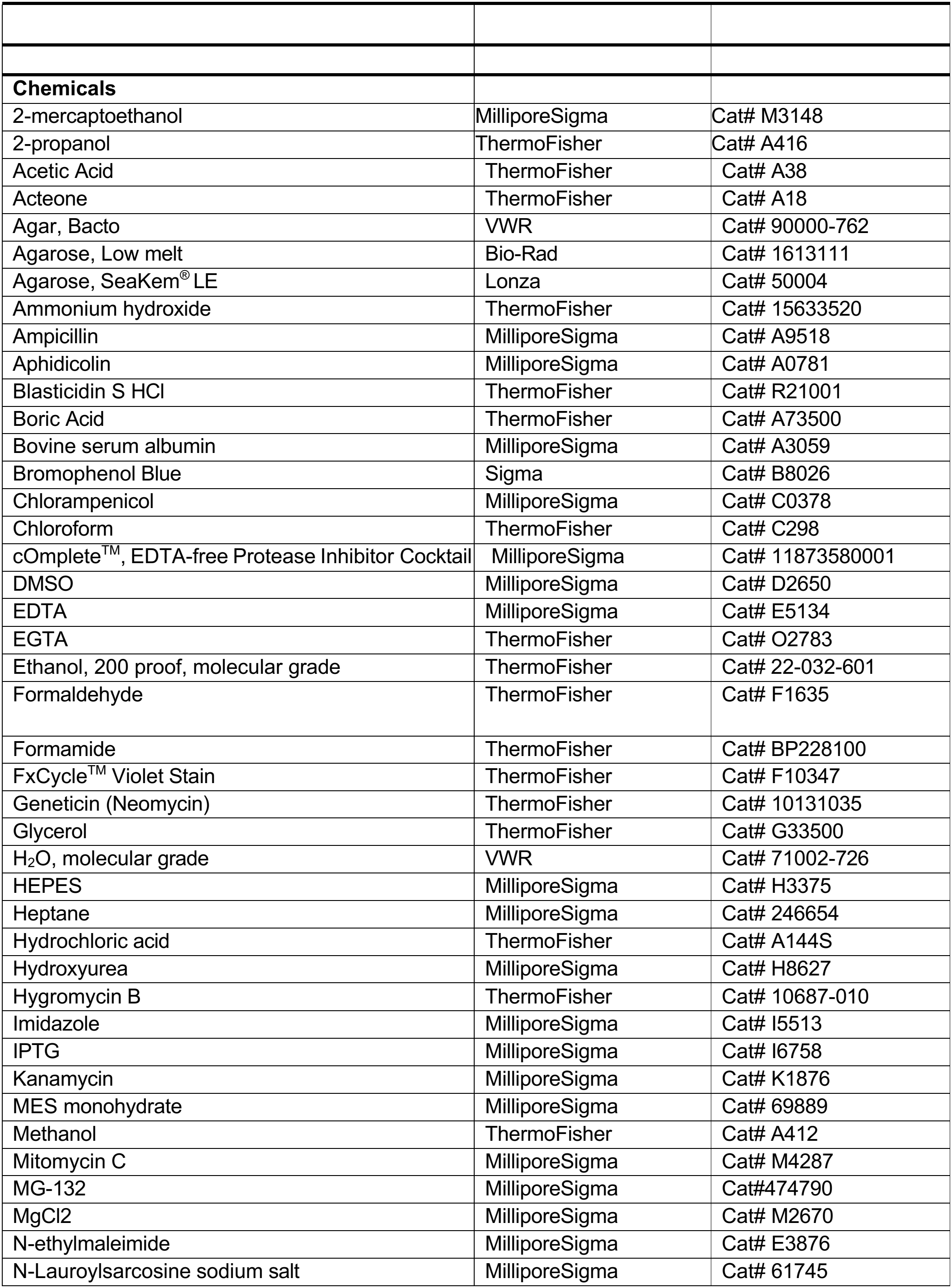
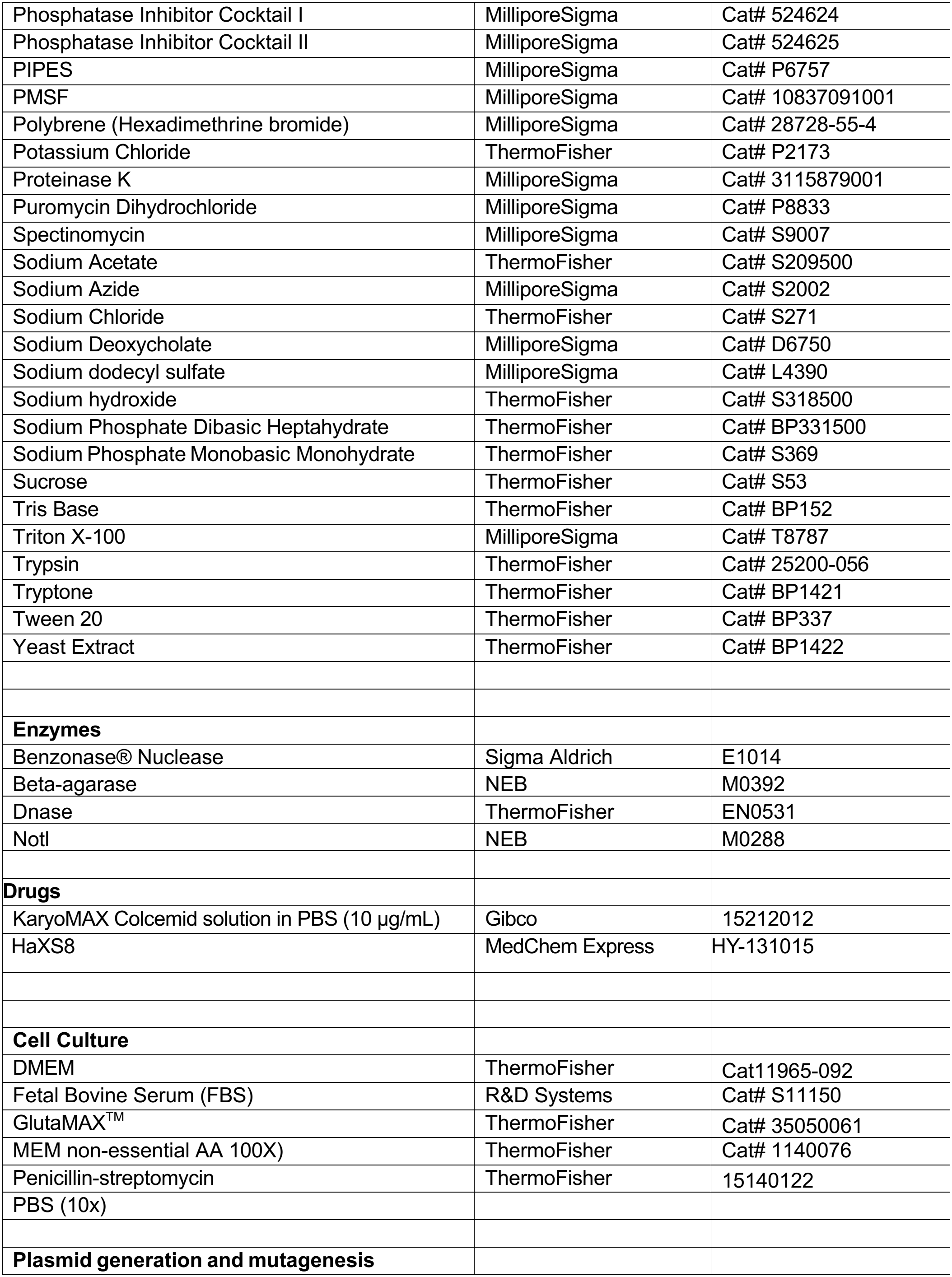
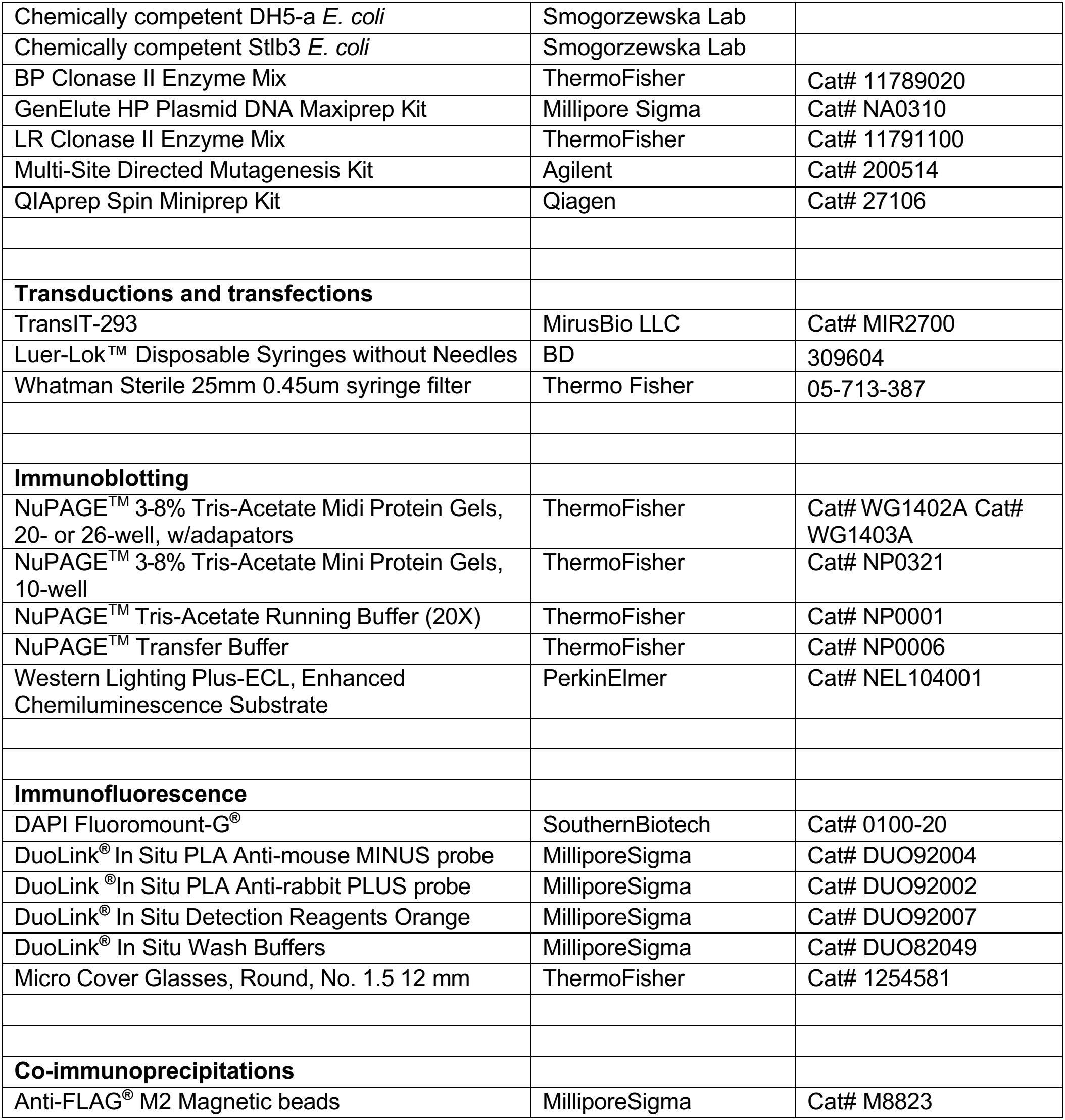

| **Plasmids** | **VENDOR** | **IDENTIFIER** |
|---|---|---|
| ***Gateway Entry Vectors*** |  |  |
| pDONR223; spectinomycin resistant; Gateway | Invitrogen, Vidal Lab |  |
| pDONR223; kanamycin resistant; Gateway | Invitrogen, Vidal Lab |  |
| pENTR-EV; spectinomycin resistant | Made by Jianping Jin | Elledge Lab |
| pENTR-hSLX4; kanamycin resistant | Made by Yonghwan Kim | Smogorzewska Lab |
| pENTR-hSLX4-IBM<sup>3A</sup> (D48A; R61A; K64A); kanamycin resistant | This paper | This paper |
| pENTR-hSLX4-UBZ<sup>4C>A</sup>; kanamycin resistant | Made by Yonghwan Kim | Smogorzewska Lab |
| pENTR-hSLX4-DM; kanamycin resistant | This paper | This paper |
| pENTR-hSNM1A; spectinomycin resistant | This paper | This paper |
| pENTR-hSNM1A-IBM<sup>4A</sup> (E7A, W11A, Y13A, K18A); spectinomycin resistant | This paper | This paper |
| pENTR-hSNM1A-UBZ<sup>2C>A</sup> (C122A, C125A); spectinomycin resistant | This paper | This paper |
| pENTR-hSNM1A-PIP<sup>2C>A</sup> (CY562A, F563A); spectinomycin resistant | This paper | This paper |
| pENTR-hSNM1A-IBM<sup>3A</sup>; UBZ<sup>2C>A</sup>; spectinomycin resistant | This paper | This paper |
| pENTR-hSNM1A-IBM<sup>3A</sup>; PIP<sup>2C>A</sup>; spectinomycin resistant | This paper | This paper |
| pENTR-hSNM1A-IBM<sup>3A</sup>; UBZ<sup>2C>A</sup>; PIP<sup>2C>A</sup>; spectinomycin resistant | This paper | This paper |
| pENTR-hFANCI; spectinomycin resistant | Smogorzewska Lab | Smogorzewska Lab |
| pENTR-hFANCI-NBD<sup>4A</sup> (K1040A, D1059A, E1067A, K1132A); spectinomycin resistant | This paper | This paper |
| pENTR-hFANCI-K523R; spectinomycin resistant | Smogorzewska Lab | Smogorzewska Lab |
| pENTR-hFANCI-DM; spectinomycin resistant | This paper | This paper |
| ***Retroviral/lentiviral expression vectors*** |  |  |
| pDEST-MSCV_IP-N-HA/Flag; Gateway destination vector | Made by Jianping Jin | Elledge Lab |
| pDEST-CMV_IP-N-HA/Flag; Gateway destination vector | Made by Jianping Jin | Elledge Lab |
| MSCV_IP-N-HA/FLAG-EV | Made by Jianping Jin | Elledge Lab |
| CMV_IP-N-HA/FLAG-EV | Made by Jianping Jin | Elledge Lab |
| MSCV_IP-N-HA/FLAG-hSLX4 | This paper | This paper |
| MSCV_IP-N-HA/FLAG-hSLX4-IBM<sup>3A</sup> | This paper | This paper |
| MSCV_IP-N-HA/FLAG-hSLX4-UBZ<sup>4C>A</sup> | This paper | This paper |
| MSCV_IP-N-HA/FLAG-hSLX4-DM | This paper | This paper |
| MSCV_IP-N-HA/FLAG-hSNM1A | This paper | This paper |
| MSCV_IP-N-HA/FLAG-hSNM1A-IBM<sup>4A</sup> | This paper | This paper |
| MSCV_IP-N-HA/FLAG-hSNM1A-UBZ<sup>2C>A</sup> | This paper | This paper |
| MSCV_IP-N-HA/FLAG-hSNM1A-IBM<sup>3A</sup>; UBZ<sup>2C>A</sup> | This paper | This paper |
| MSCV_IP-N-HA/FLAG-hSNM1A-IBM<sup>3A</sup>; PIP<sup>2C>A</sup> | This paper | This paper |
| MSCV_IP-N-HA/FLAG-hSNM1A-IBM<sup>3A</sup>; UBZ<sup>2C>A</sup>; PIP<sup>2C>A</sup> | This paper | This paper |
| MSCV_IP-N-HA/FLAG-hFANCI | This paper | This paper |
| MSCV_IP-N-HA/FLAG-hFANCI-NBD<sup>4A</sup> | This paper | This paper |
| MSCV_IP-N-HA/FLAG-hFANCI-K523R | This paper | This paper |
| MSCV_IP-N-HA/FLAG-hFANCI-DM | This paper | This paper |
| ***Packaging Constructs*** |  |  |
| VSV-G; retroviral packaging |  |  |
| Gagpol; retroviral packaging |  |  |
| pMD2.G (VSV-G envelope expressing plasmid); lentiviral packaging | Addgene | #12259 |
| psPAX2; lentiviral packaging | Addgene | #12260 |
| ***Yeast-Two Hybrid Constructs*** |  |  |
| pGAD-T7; amplicillin resistant | Made by Jiayi Fan | Zhao Lab |
| pGBK-T7; kanmyicin resistant | Made by Jiayi Fan | Zhao Lab |
| pGAD-T7-hSLX4:1-672 | This paper | This paper |
| pGAD-T7-hSLX4:1-672-IBM<sup>3A</sup> | This paper | This paper |
| pGAD-T7-dSNM1A | This paper | This paper |
| pGAD-T7-dSNM1A-IBM<sup>4A</sup> | This paper | This paper |
| pGBK-T7-FANCI | This paper | This paper |
| pGBK-T7-FANCI-NBD<sup>4A</sup> | This paper | This paper |
| pGBK-T7-XPF | This paper | This paper |
| pGBK-T7-PCNA | This paper | This paper |
|  | **Source** | **Identifier** |
| **Antibodies** |  |  |
| Rabbit polyclonal anti-FANCD2 WB/IF/PLA: 1:2000, | Fortis Life Sciences | Cat# A302-174A |
| Rabbit polyclonal anti-FANCI WB: 1:1000, IF/PLA: 1:2000 | Fortis Life Sciencies | Cat# A301-254A |
| Mouse monoclonal anti-XPF, WB: 1:500, IF/PLA: 1:1000 | NeoMarkers | Cat# MS-1385 |
| Rabbit monoclonal anti-HA tag, WB/IF: 1:1000 | Cell Signaling Technology | Cat# C29F4, RRID:AB_1549585 |
| Mouse monoclonal anti-PCNA (PC10), WB: 1:1000 | Santa Cruz | Cat# sc-56, RRID:AB_628110) |
| Mouse monoclonal anti-FLAG (M2), IF: 1:1000 | Sigma-Aldrich | Cat# F1804, RRID:AB_262044 |
| Mouse monoclonal anti-tubulin (DM1A), WB: 1:5000 | Millipore | Cat# T9026 |
| Rabbit polyclonal anti-H3, WB: 1:1000 | Cell Signaling Technology | Cat# 9715 |
| Rabbit polyclonal anti-SNM1A, WB: 1:1000 | Fortis Life Sciences | Cat# A303-747A |
| **Chemicals** |  |  |
| 2-mercaptoethanol | MilliporeSigma | Cat# M3148 |
| 2-propanol | ThermoFisher | Cat# A416 |
| Acetic Acid | ThermoFisher | Cat# A38 |
| Acteone | ThermoFisher | Cat# A18 |
| Agar, Bacto | VWR | Cat# 90000-762 |
| Agarose, Low melt | Bio-Rad | Cat# 1613111 |
| Agarose, SeaKem<sup>®</sup> LE | Lonza | Cat# 50004 |
| Ammonium hydroxide | ThermoFisher | Cat# 15633520 |
| Ampicillin | MilliporeSigma | Cat# A9518 |
| Aphidicolin | MilliporeSigma | Cat# A0781 |
| Blasticidin S HCl | ThermoFisher | Cat# R21001 |
| Boric Acid | ThermoFisher | Cat# A73500 |
| Bovine serum albumin | MilliporeSigma | Cat# A3059 |
| Bromophenol Blue | Sigma | Cat# B8026 |
| Chlorampenicol | MilliporeSigma | Cat# C0378 |
| Chloroform | ThermoFisher | Cat# C298 |
| cOmplete<sup>TM</sup>, EDTA-free Protease Inhibitor Cocktail | MilliporeSigma | Cat# 11873580001 |
| DMSO | MilliporeSigma | Cat# D2650 |
| EDTA | MilliporeSigma | Cat# E5134 |
| EGTA | ThermoFisher | Cat# O2783 |
| Ethanol, 200 proof, molecular grade | ThermoFisher | Cat# 22-032-601 |
| Formaldehyde | ThermoFisher | Cat# F1635 |
| Formamide | ThermoFisher | Cat# BP228100 |
| FxCycle<sup>TM</sup> Violet Stain | ThermoFisher | Cat# F10347 |
| Geneticin (Neomycin) | ThermoFisher | Cat# 10131035 |
| Glycerol | ThermoFisher | Cat# G33500 |
| H<sub>2</sub>O, molecular grade | VWR | Cat# 71002-726 |
| HEPES | MilliporeSigma | Cat# H3375 |
| Heptane | MilliporeSigma | Cat# 246654 |
| Hydrochloric acid | ThermoFisher | Cat# A144S |
| Hydroxyurea | MilliporeSigma | Cat# H8627 |
| Hygromycin B | ThermoFisher | Cat# 10687-010 |
| Imidazole | MilliporeSigma | Cat# I5513 |
| IPTG | MilliporeSigma | Cat# I6758 |
| Kanamycin | MilliporeSigma | Cat# K1876 |
| MES monohydrate | MilliporeSigma | Cat# 69889 |
| Methanol | ThermoFisher | Cat# A412 |
| Mitomycin C | MilliporeSigma | Cat# M4287 |
| MG-132 | MilliporeSigma | Cat#474790 |
| MgCl2 | MilliporeSigma | Cat# M2670 |
| N-ethylmaleimide | MilliporeSigma | Cat# E3876 |
| N-Lauroylsarcosine sodium salt | MilliporeSigma | Cat# 61745 |
| Phosphatase Inhibitor Cocktail I | MilliporeSigma | Cat# 524624 |
| Phosphatase Inhibitor Cocktail II | MilliporeSigma | Cat# 524625 |
| PIPES | MilliporeSigma | Cat# P6757 |
| PMSF | MilliporeSigma | Cat# 10837091001 |
| Polybrene (Hexadimethrine bromide) | MilliporeSigma | Cat# 28728-55-4 |
| Potassium Chloride | ThermoFisher | Cat# P2173 |
| Proteinase K | MilliporeSigma | Cat# 3115879001 |
| Puromycin Dihydrochloride | MilliporeSigma | Cat# P8833 |
| Spectinomycin | MilliporeSigma | Cat# S9007 |
| Sodium Acetate | ThermoFisher | Cat# S209500 |
| Sodium Azide | MilliporeSigma | Cat# S2002 |
| Sodium Chloride | ThermoFisher | Cat# S271 |
| Sodium Deoxycholate | MilliporeSigma | Cat# D6750 |
| Sodium dodecyl sulfate | MilliporeSigma | Cat# L4390 |
| Sodium hydroxide | ThermoFisher | Cat# S318500 |
| Sodium Phosphate Dibasic Heptahydrate | ThermoFisher | Cat# BP331500 |
| Sodium Phosphate Monobasic Monohydrate | ThermoFisher | Cat# S369 |
| Sucrose | ThermoFisher | Cat# S53 |
| Tris Base | ThermoFisher | Cat# BP152 |
| Triton X-100 | MilliporeSigma | Cat# T8787 |
| Trypsin | ThermoFisher | Cat# 25200-056 |
| Tryptone | ThermoFisher | Cat# BP1421 |
| Tween 20 | ThermoFisher | Cat# BP337 |
| Yeast Extract | ThermoFisher | Cat# BP1422 |
| **Enzymes** |  |  |
| Benzonase® Nuclease | Sigma Aldrich | E1014 |
| Beta-agarase | NEB | M0392 |
| Dnase | ThermoFisher | EN0531 |
| NotI | NEB | M0288 |
| **Drugs** |  |  |
| KaryoMAX Colcemid solution in PBS (10 µg/mL) | Gibco | 15212012 |
| HaXS8 | MedChem Express | HY-131015 |
| **Cell Culture** |  |  |
| DMEM | ThermoFisher | Cat11965-092 |
| Fetal Bovine Serum (FBS) | R&D Systems | Cat# S11150 |
| GlutaMAX<sup>TM</sup> | ThermoFisher | Cat# 35050061 |
| MEM non-essential AA 100X) | ThermoFisher | Cat# 1140076 |
| Penicillin-streptomycin | ThermoFisher | 15140122 |
| PBS (10x) |  |  |
| **Plasmid generation and mutagenesis** |  |  |
| Chemically competent DH5-a *E. coli* | Smogorzewska Lab |  |
| Chemically competent Stlb3 *E. coli* | Smogorzewska Lab |  |
| BP Clonase II Enzyme Mix | ThermoFisher | Cat# 11789020 |
| GenElute HP Plasmid DNA Maxiprep Kit | Millipore Sigma | Cat# NA0310 |
| LR Clonase II Enzyme Mix | ThermoFisher | Cat# 11791100 |
| Multi-Site Directed Mutagenesis Kit | Agilent | Cat# 200514 |
| QIAprep Spin Miniprep Kit | Qiagen | Cat# 27106 |
| **Transductions and transfections** |  |  |
| TransIT-293 | MirusBio LLC | Cat# MIR2700 |
| Luer-Lok™ Disposable Syringes without Needles | BD | 309604 |
| Whatman Sterile 25mm 0.45um syringe filter | Thermo Fisher | 05-713-387 |
| **Immunoblotting** |  |  |
| NuPAGE<sup>TM</sup> 3-8% Tris-Acetate Midi Protein Gels, 20- or 26-well, w/adapators | ThermoFisher | Cat# WG1402A Cat# WG1403A |
| NuPAGE<sup>TM</sup> 3-8% Tris-Acetate Mini Protein Gels, 10-well | ThermoFisher | Cat# NP0321 |
| NuPAGE<sup>TM</sup> Tris-Acetate Running Buffer (20X) | ThermoFisher | Cat# NP0001 |
| NuPAGE<sup>TM</sup> Transfer Buffer | ThermoFisher | Cat# NP0006 |
| Western Lighting Plus-ECL, Enhanced Chemiluminescence Substrate | PerkinElmer | Cat# NEL104001 |
| **Immunofluorescence** |  |  |
| DAPI Fluoromount-G<sup>®</sup> | SouthernBiotech | Cat# 0100-20 |
| DuoLink<sup>®</sup> In Situ PLA Anti-mouse MINUS probe | MilliporeSigma | Cat# DUO92004 |
| DuoLink<sup>®</sup>In Situ PLA Anti-rabbit PLUS probe | MilliporeSigma | Cat# DUO92002 |
| DuoLink<sup>®</sup> In Situ Detection Reagents Orange | MilliporeSigma | Cat# DUO92007 |
| DuoLink<sup>®</sup> In Situ Wash Buffers | MilliporeSigma | Cat# DUO82049 |
| Micro Cover Glasses, Round, No. 1.5 12 mm | ThermoFisher | Cat# 1254581 |
| **Co-immunoprecipitations** |  |  |
| Anti-FLAG<sup>®</sup> M2 Magnetic beads | MilliporeSigma | Cat# M8823 |

